# Gestation and Longevity: A developmental model for predicting maximum lifespan in mammals

**DOI:** 10.64898/2026.12.22.776006

**Authors:** Zilong Wu, Senyan Zhang

## Abstract

Body mass is a well-established correlate of mammalian longevity, yet domestic cats and tigers have comparable maximum recorded lifespans despite a greater than thirtyfold difference in adult mass. Their gestation lengths are much closer in magnitude. This observation motivates the hypothesis tested here: the time required for development contains information about longevity beyond that provided by body mass. Across 644 eutherian mammals from AnAge release 15, a doubling of gestation length was associated with a 14% increase in predicted maximum lifespan after accounting for adult mass and phylogeny. Adding gestation reduced leave-one-order-out prediction error from 0.1736 to 0.1467. Guinea pigs and naked mole-rats, however, have nearly identical gestation lengths and markedly different lifespans. To address this limitation, we define developmental duration (D) as the interval from fertilization to female sexual maturity and prenatal fraction (F) as the proportion of that interval preceding birth. A model incorporating mass, D and F achieved a prediction error of 0.1361, similar to the 0.1364 obtained with mass, gestation and age at maturity. Prenatal fraction improved predictions of birth mass and postnatal eye-opening time but contributed little to prediction of weaning mass. Longer developmental duration was associated with lower annual somatic mutation rates in ten matched species and slower protein degradation in seven species. Across 46 wild mammals, doubling D was associated with an approximately twofold increase in the doubling time of the age-dependent mortality component, although postnatal age at maturity performed comparably as a predictor. These observations motivate a testable hypothesis that developmental and adult cellular processes may share aspects of a common biological timescale. They establish predictive associations, not a causal mechanism.

## 1. Body size and longevity — Animals of markedly different size can have comparable lifespans

Large mammals generally live longer than small mammals. In AnAge release 15, the maximum recorded lifespan of the bowhead whale is 211 years, compared with 79.6 years for the Asian elephant, 65 years for the African elephant and four years for the house mouse. Across this range of body sizes, longevity appears to follow a common scaling relationship.

Yet the relationship is far less informative in some comparisons between closely related animals. The domestic cat weighs approximately 3.9 kg, whereas the tiger weighs approximately 120 kg. Despite a greater than thirtyfold difference in mass, their maximum recorded lifespans are 30 and 26.3 years, respectively. Body mass alone cannot explain why their lifespans are so similar. The domestic-cat values above are taken from AnAge release 15. Because the lifespan record is graded Questionable, the cat is not included in the 644-species main sample used below. The tiger is included in that sample.

What other biological characteristic might these animals share that is relevant to longevity?

### 1.1. The gestation hypothesis — The time required to build an organism may help predict its lifespan

Domestic cats and tigers share a less conspicuous characteristic: gestation lasts approximately 65 days in the cat and 105 days in the tiger. Relative to their enormous difference in adult mass, the time spent developing before birth is remarkably similar in magnitude.

This observation suggests that longevity may be related not only to the size an organism ultimately attains, but also to the time required to develop. Gestation offers an accessible initial measure of developmental time across mammals. The hypothesis tested here is that it can improve lifespan prediction beyond body mass alone.

Previous comparative studies have examined developmental schedules, sexual maturity and longevity [1,2]. Our starting point is a specific predictive question: does gestation retain information about maximum lifespan after accounting for adult mass and shared ancestry?

## 2. Testing the gestation hypothesis — Gestation predicts longevity beyond adult mass

Across 644 eutherian mammals, the log-log slope relating maximum lifespan to gestation was 0.194 (95% interval 0.103–0.285) after accounting for mass and phylogeny. At a given adult mass, a species with a gestation of 100 days is predicted to live approximately 14% longer than one with a gestation of 50 days (7–22%). For estimated adult maximum lifespan, the corresponding slope was 0.191 (0.095–0.287).

**Figure 1.**
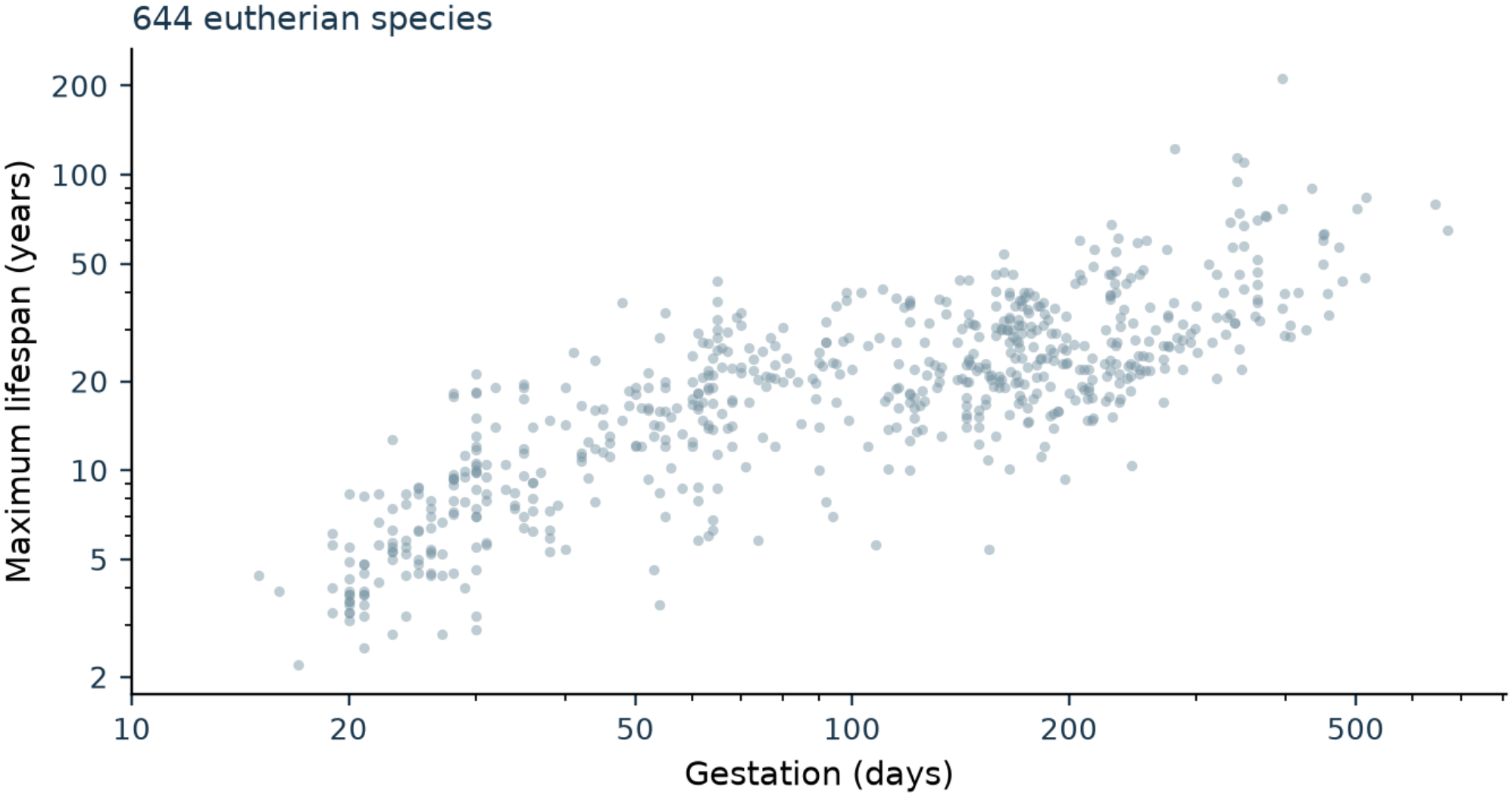
Gestation and maximum lifespan across 644 eutherian mammals. Each point represents a species; both axes are logarithmic. Raw observations are shown without adjustment for mass or phylogeny.

Association alone, however, does not establish predictive usefulness. In leave-one-order-out validation, the mass-only model yielded a mean absolute log error of 0.1736. Adding gestation reduced this to 0.1467, an improvement of approximately 15.5%. Prediction improved in most held-out orders.

The initial observation in cats and tigers thus finds support across a much broader taxonomic sample. Gestation provides predictive information not captured by adult mass alone.

Two species in this dataset nevertheless present a particularly striking contrast.

## 3. Guinea pigs and naked mole-rats — Similar gestation lengths need not imply similar lifespans

Gestation lasts 68 days in the guinea pig and 70 days in the naked mole-rat. Their maximum recorded lifespans, however, are 12 and 31 years, respectively.

**Figure 2.**
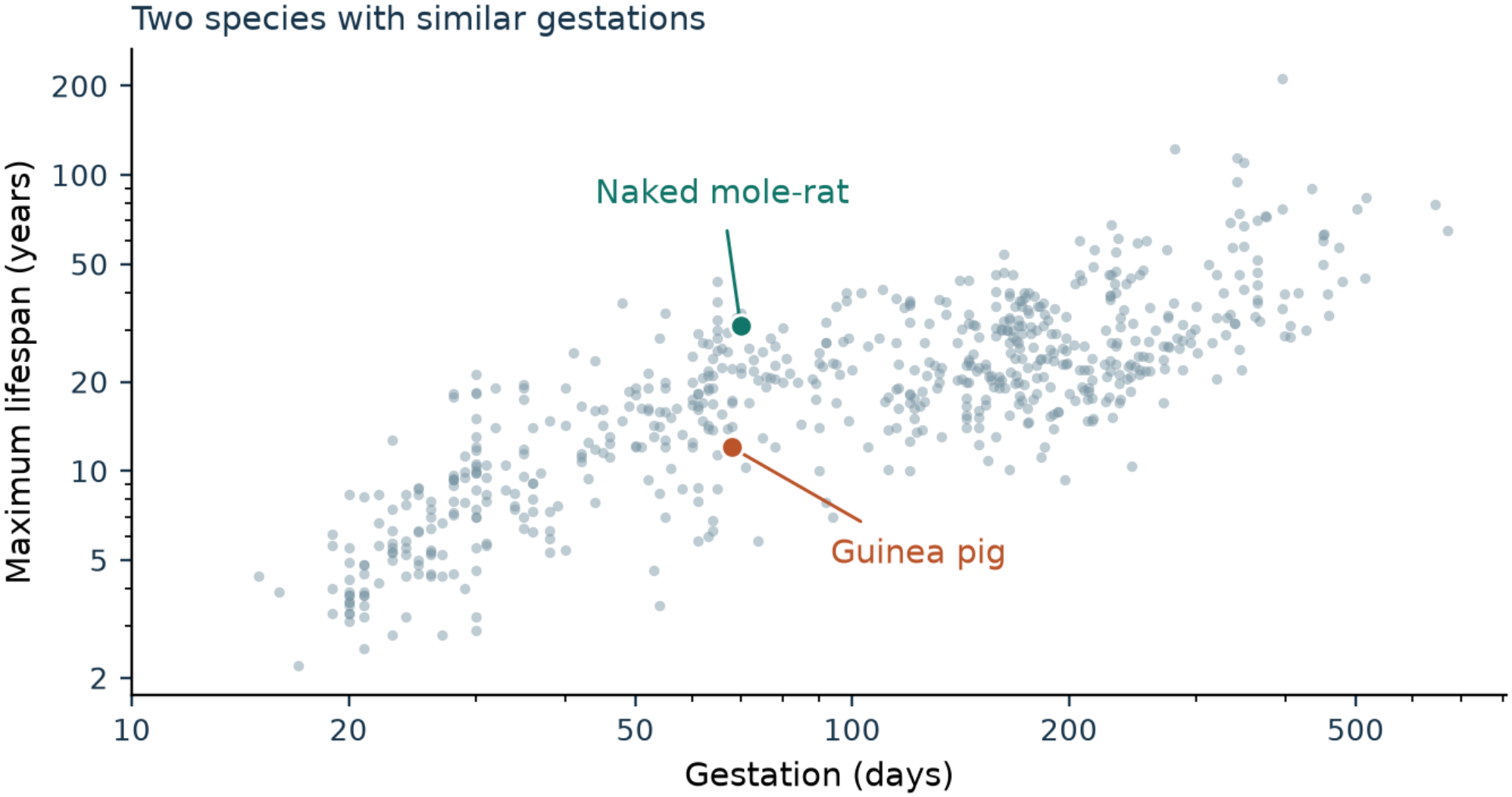
Guinea pigs and naked mole-rats within the 644-species dataset. Their gestation lengths nearly coincide, whereas their maximum recorded lifespans differ by 19 years.

This comparison reverses the pattern that prompted the original hypothesis. Cats and tigers differ enormously in mass but have similar lifespans; guinea pigs and naked mole-rats have nearly identical gestation lengths but markedly different lifespans.

Gestation remains a useful predictor across mammals, yet it cannot by itself explain this contrast.

Table 1 reports leave-one-order-out predictions. Both species belong to Rodentia, so that order was excluded from the training sample. The mass-only model predicted maximum lifespans of 15.1 and 9.8 years; adding gestation gave 14.5 and 9.8 years; the model with mass, D and F gave 11.8 and 9.8 years. The guinea-pig prediction moved toward the recorded 12 years as developmental information was added. The naked mole-rat prediction remained far below the recorded 31 years.

**Table 1.**
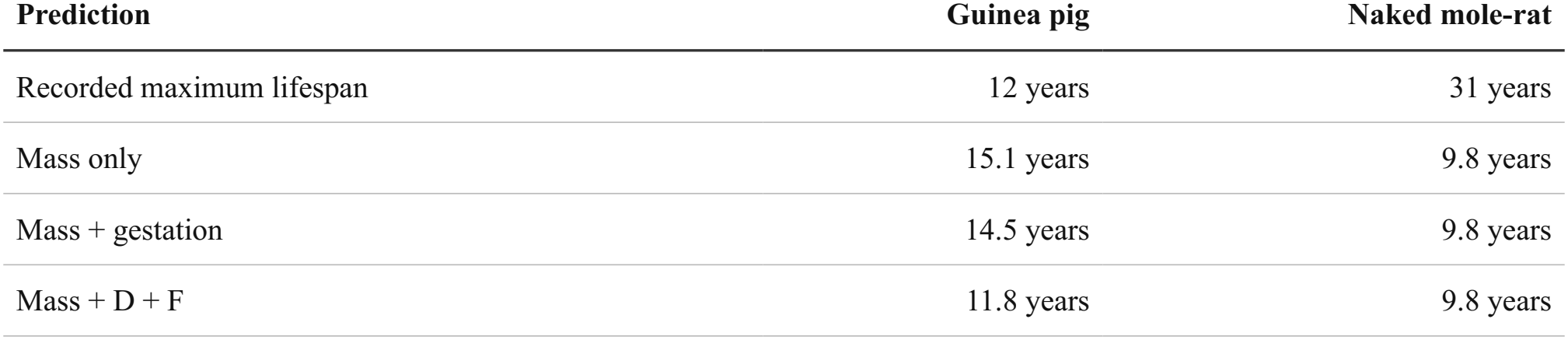
Recorded maximum lifespans and leave-one-order-out predictions for the guinea pig and the naked mole-rat. Predictions are fixed-effect extrapolations from the fold in which Rodentia was held out, not full-sample fitted values.

| **Prediction** | **Guinea pig** | **Naked mole-rat** |
|---|---|---|
| Recorded maximum lifespan | 12 years | 31 years |
| Mass only | 15.1 years | 9.8 years |
| Mass + gestation | 14.5 years | 9.8 years |
| Mass + D + F | 11.8 years | 9.8 years |

Does developmental time fail to capture the relevant biology, or does gestation fail to capture developmental time?

The distinction requires reconsidering the event that defines the end of gestation: birth.

## 4. From fertilization to sexual maturity — Birth is an intermediate developmental event

Mammals enter the postnatal environment at markedly different stages of development. Some newborns can see, stand and walk; others must acquire these abilities outside the uterus. Birth changes the environment and route of nutrient acquisition, but development continues.

Gestation therefore measures the time to a reproductive event rather than the time to a uniform developmental endpoint. We extend the observation window to female sexual maturity and define two variables:

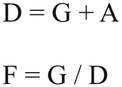

D is the total developmental interval in days, and F is the fraction of that interval preceding birth (0 < F < 1). Sexual maturity denotes the onset of reproductive competence, not the simultaneous completion of development in all tissues. G and A can be recovered from D and F; the two parameterizations nevertheless produce different functional forms in log-linear models.

**Figure 3.**
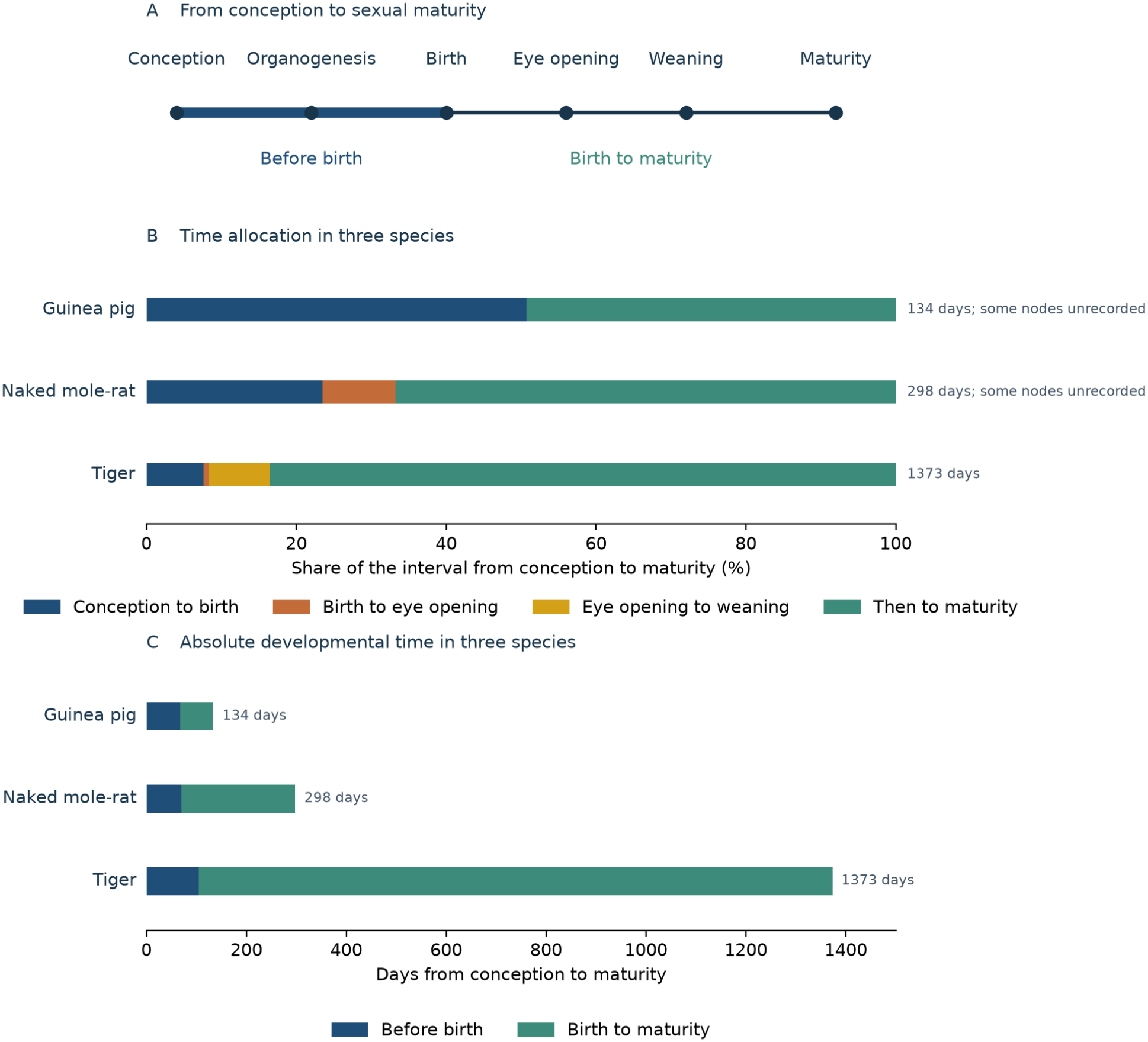
Developmental milestones, allocation of time, and absolute developmental time in three species. Panel A shows fertilization, completion of organogenesis, birth, eye opening, weaning and sexual maturity as an illustrative sequence. Panel B expresses intervals as fractions of D. Panel C shows the absolute prenatal and postnatal intervals in days. Eye-opening and weaning records are missing for the guinea pig; weaning records are missing for the naked mole-rat. These examples illustrate temporal allocation and total duration rather than mass-adjusted comparisons.

Organogenesis timing is available for only a few species. Birth and female maturity records are available for all 644 species; PanTHERIA provides eye-opening records for 218 [8], and AnAge provides weaning ages for 457. Among 191 species with consistent ordering of birth, eye opening, weaning and maturity, the median fractions of D assigned to the four successive intervals were 15.3%, 3.7%, 9.5% and 66.8%. These independently calculated medians need not sum to 100%.

The guinea pig reaches female sexual maturity approximately 134 days after fertilization, with 51% of that interval preceding birth. The naked mole-rat requires 298 days, of which 23% precedes birth; eye opening occurs approximately 29 days after birth. In the tiger, D is 1,373 days and gestation accounts for approximately 8%; eye opening and weaning occur at approximately 9 and 121 postnatal days.

The nearly identical gestations of the guinea pig and naked mole-rat thus conceal a substantial difference in total developmental duration. These fractions describe elapsed time, not the fraction of biological development completed.

Additional milestones, including walking, pelage formation, hearing and first ovulation, would refine the developmental timeline, but comparable records are not available across the main sample. Delayed implantation also complicates interpretation because databases differ in their treatment of developmental arrest. D is consequently an approximation.

For eye-opening analyses, one day was added to the postnatal waiting time before log transformation, allowing inclusion of species whose eyes are open at birth. Birth and weaning mass analyses used 225 species with complete birth mass, weaning mass, weaning age and litter size records, and additionally adjusted for litter size.

## 5. Developmental and cellular evidence — Developmental tempo and state at birth are distinct characteristics

### 5.1. The segmentation clock — Early developmental tempo can be measured directly

Lázaro et al. measured segmentation-clock periods in induced presomitic mesoderm from six mammals [12]. In the five species with organogenesis timing records, longer segmentation-clock periods corresponded to later completion of organogenesis (linear R^2^ = 0.985).

**Table 2.**
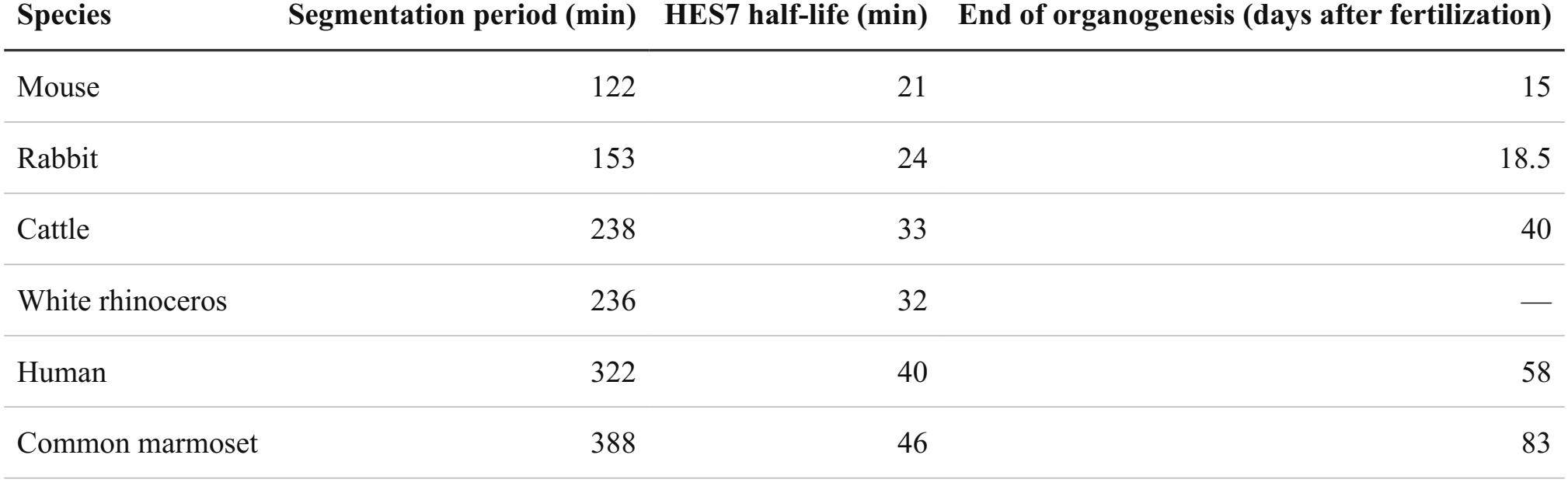
Early developmental kinetics.

HES7 half-life varied in the same direction, but both measures belong to the same oscillator and are not independent confirmations. These observations establish that species differences in early developmental tempo can be measured at the cellular level. The sample is too small to estimate a reliable lifespan slope after adjustment for mass and phylogeny. Excluding the two primates leaves only three species, and the relationship with lifespan residuals depends on the mass adjustment. Segmentation-clock measurements were therefore not included in the lifespan models.

### 5.2. State at birth — Prenatal fraction is most informative early in life

Among 225 species, the slope of birth mass against F was 0.688 (0.474–0.903), controlling for M, D and litter size. Adding F reduced leave-one-order-out prediction error from 0.2324 to 0.1553. For weaning mass, the slope was 0.243 (0.023–0.463), but prediction error scarcely changed, from 0.2143 to 0.2142. Doubling F at fixed covariates corresponds to approximately 61% greater birth mass and 18% greater weaning mass.

Across 218 species, the slope for postnatal eye-opening time plus one day was −1.018 (−1.287 to −0.750), controlling for M and D. Prediction error fell from 0.4591 to 0.3239. Excluding species with eyes open at birth left 174 species and a slope of −0.505 (−0.725 to −0.286). Later birth can itself shorten the postnatal waiting interval; the result does not establish accelerated ocular development.

**Table 3.** Held-out prediction errors before and after adding prenatal fraction.

| **Outcome** | **Species** | **Held-out group** | **M + D** | **M + D + F** |
|---|---|---|---|---|
| Birth mass* | 225 | Order | 0.2324 | 0.1553 |
| Weaning mass* | 225 | Order | 0.2143 | 0.2142 |
| Eye-opening time + 1 day | 218 | Order | 0.4591 | 0.3239 |
| Adult maximum lifespan | 644 | Order | 0.1630 | 0.1474 |
| Maximum lifespan | 644 | Order | 0.1493 | 0.1361 |
| Female wild mortality doubling time H | 46 | Family | 0.1769 | 0.1809 |

\*Both mass models additionally control for litter size.

Prenatal fraction is particularly informative at birth, but its incremental value for mass prediction has almost disappeared by weaning. Without repeated measurements at standardized ages, this cannot establish catch-up growth. After adjustment for M, D and F, eye-opening time contributes little to adult lifespan prediction. These observations raise a different question: might overall developmental duration have a more persistent biological significance than the timing of birth?

## 6. Molecular and genetic evidence — Developmental duration may be associated with adult cellular kinetics

Building an organism and maintaining it throughout adult life depend on many of the same fundamental cellular processes. If developmental tempo reflects a broader biological timescale, differences might persist in adult tissues.

### 6.1. Somatic mutations — Longer development is associated with lower annual mutation accumulation

Somatic mutation data were obtained from Cagan et al.’s study of colonic crypts [10]. Median annual substitution rates were calculated within individuals and then across individuals within each species. Records requiring substitution of a related wild species or domesticated form were excluded, leaving ten exact species matches.

Controlling for mass, the slope of annual mutation rate against D was −0.947 (−1.385 to −0.509). With lambda fixed at one, it was −0.571 (−1.343 to 0.201). Adding maximum lifespan reduced the D slope to −0.151 (−0.729 to 0.426). Thus, the data do not establish an association independent of lifespan itself.

Only the lion overlaps with the 46-species wild mortality sample. Although mutation and mortality doubling-time slopes have opposite signs and magnitudes near one, this is not evidence of a causal relationship within the same species. Adding gestation to a mass-and-maturity model reduced held-out error from 0.273 to 0.097 in the ten-species mutation sample; generalizability remains uncertain.

### 6.2. Protein turnover — Longer development is associated with slower protein degradation

Fibroblast protein turnover data were obtained from Swovick et al. [11]. Positive degradation rates were aggregated by gene name, with the two bowhead whale replicates weighted equally. The primary analysis used 671 gene names measured in all seven species. The slope against D, controlling for mass, was −0.159 (−0.294 to −0.025); using all proteins measured in each species yielded −0.145 (−0.277 to −0.014).

Slower protein degradation does not necessarily imply superior tissue maintenance, and shared gene names do not guarantee strict orthology. These small datasets provide exploratory evidence of associations between developmental duration and adult molecular kinetics, but do not establish continuity between embryonic and adult processes.

## 7. Developmental duration and mortality — Longer development is associated with slower actuarial ageing

Longevity may increase through reduced mortality early in life, slower age-dependent increases in mortality, or both [3,4]. Maximum lifespan records alone cannot distinguish these possibilities.

### 7.1. Maximum lifespan

In the 644-species model of adult maximum lifespan incorporating M, D and F, the slopes for D and F were 0.248 and 0.158. Using G and A directly yielded a leave-one-order-out error of 0.1475, almost identical to the D-and-F model (0.1474). Among 541 species with birth mass and litter size records, additional adjustment for these traits reduced the F slope from 0.153 to 0.066 (−0.045 to 0.178). Prenatal fraction therefore appears to provide relatively limited independent information about adult longevity once these characteristics are included.

### 7.2. Wild mortality and the rate of actuarial ageing

Wild mammal life-table parameters were obtained from supplementary dataset S3 of Lemaître et al. [4]. Subspecies were consolidated, humans and the 15 species previously used in AnAge mortality-doubling analyses were excluded, and the remainder matched to the main dataset. The resulting sample comprised 62 female populations representing 46 species and 21 families. Multiple populations were averaged on the log scale within species.

The original Siler model separates mortality into a declining early-life component, a constant component and an exponentially increasing age-dependent component. Let b1 denote the exponent of the latter. Its doubling time is H = ln(2)/b1, in years. This is not necessarily the doubling time of total mortality. S denotes conditional median age at death among individuals surviving to the adult threshold defined in the original study.

For paired comparisons, we fitted log Y = α + β1 log M + β2 log D + β3 log F + ε, with Y equal to S, H or S/H. Regression of the log ratio directly tests the difference between slopes. This analysis was added after examination of median death age in a larger 71-species sample; joint estimation uncertainty in the original life-table parameters was not propagated.

Controlling for mass, but not for prenatal fraction, the slope of H against D was 0.984 (0.663–1.305). When mass and prenatal fraction were both controlled, the slope was 0.972 (0.554–1.389). Doubling D corresponds to a 1.98-fold increase in H (1.58–2.47). The interval accommodates both near-proportional scaling and appreciable departures from it. Restricting the analysis to longitudinal cohorts yielded a slope of 0.968 (36 species); excluding rodents yielded 1.007 (37 species); male mortality data yielded 1.051 (46 species).

**Figure 4.**
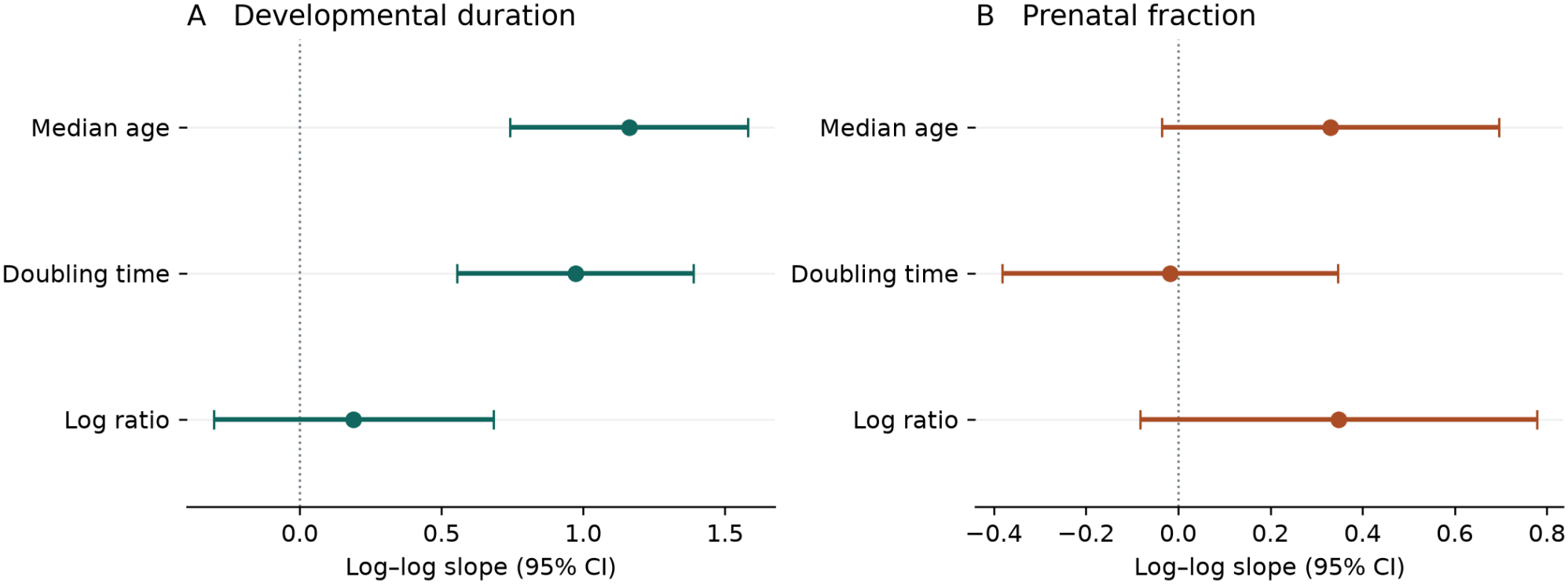
Paired comparisons across 46 wild mammals. Slopes for D and F are shown for S, H and S/H, controlling for mass and the other developmental variable. Horizontal lines represent 95% intervals.

In the 71-species sample, the slope of S against F was 0.503 (0.197–0.810). In the paired 46-species sample, the corresponding slope was 0.330 (−0.035 to 0.696), compared with −0.017 (−0.381 to 0.346) for H. The slope for S/H was 0.348 (−0.082 to 0.778). Leaving out individual families produced positive point estimates from 0.247 to 0.452, but the full-sample interval includes zero.

Equations previously fitted to 15 AnAge species were applied without refitting to the 46 wild species. Species-weighted mean absolute log error fell from 0.303 for mass alone to 0.196 for mass and D; mass and A yielded 0.193. The training outcome was total mortality doubling time, whereas the external outcome was the Siler age-dependent component. The D model overpredicted by an average of 0.107 log units. Within the wild sample, leave-one-family-out errors were 0.1763 for mass and A and 0.1769 for mass and D. Adding G to the mass-and-A model yielded 0.1804; the partial slope for G was 0.122 (−0.230 to 0.475).

### 7.3. Sensitivity and sample limitations

Estimated lambda was close to zero. Across 100 sampled trees, the D slope remained near 0.984. With lambda fixed at one it was 0.824 (0.187–1.461). Family-level resampling with 5,000 ordinary least squares fits yielded a 95% percentile interval of 0.675–1.284. Bovids account for 12 of the 46 species. Trait availability, uneven observation intensity and the mixture of captive and wild records limit generalizability. F measures time allocation rather than maternal energetic investment.

## 8. Discussion — From gestation to a developmental model of maximum lifespan

### 8.1. Prediction equations

The original question was whether the time required for development could improve lifespan prediction. In leave-one-order-out validation, maximum lifespan prediction error fell from 0.1736 for mass alone to 0.1467 after adding gestation, and to 0.1364 after adding postnatal maturity age. The D-and-F model yielded 0.1361.

When only mass and gestation are available:

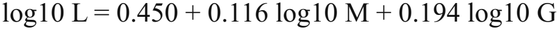

When postnatal female maturity age in years (Ay) is also available:

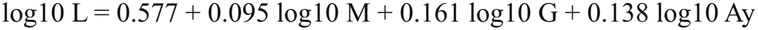

Our preferred developmental parameterization is:

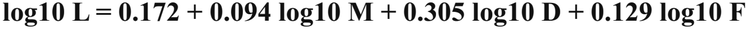

L is maximum lifespan in years, M is mass in grams, G and D are in days, Ay is in years, and F is dimensionless. Exponentiating base ten gives the predicted maximum lifespan in years. Coefficients are from the full 644-species PGLS fit; coefficients were re-estimated for each held-out order during validation.

**Figure 5.**
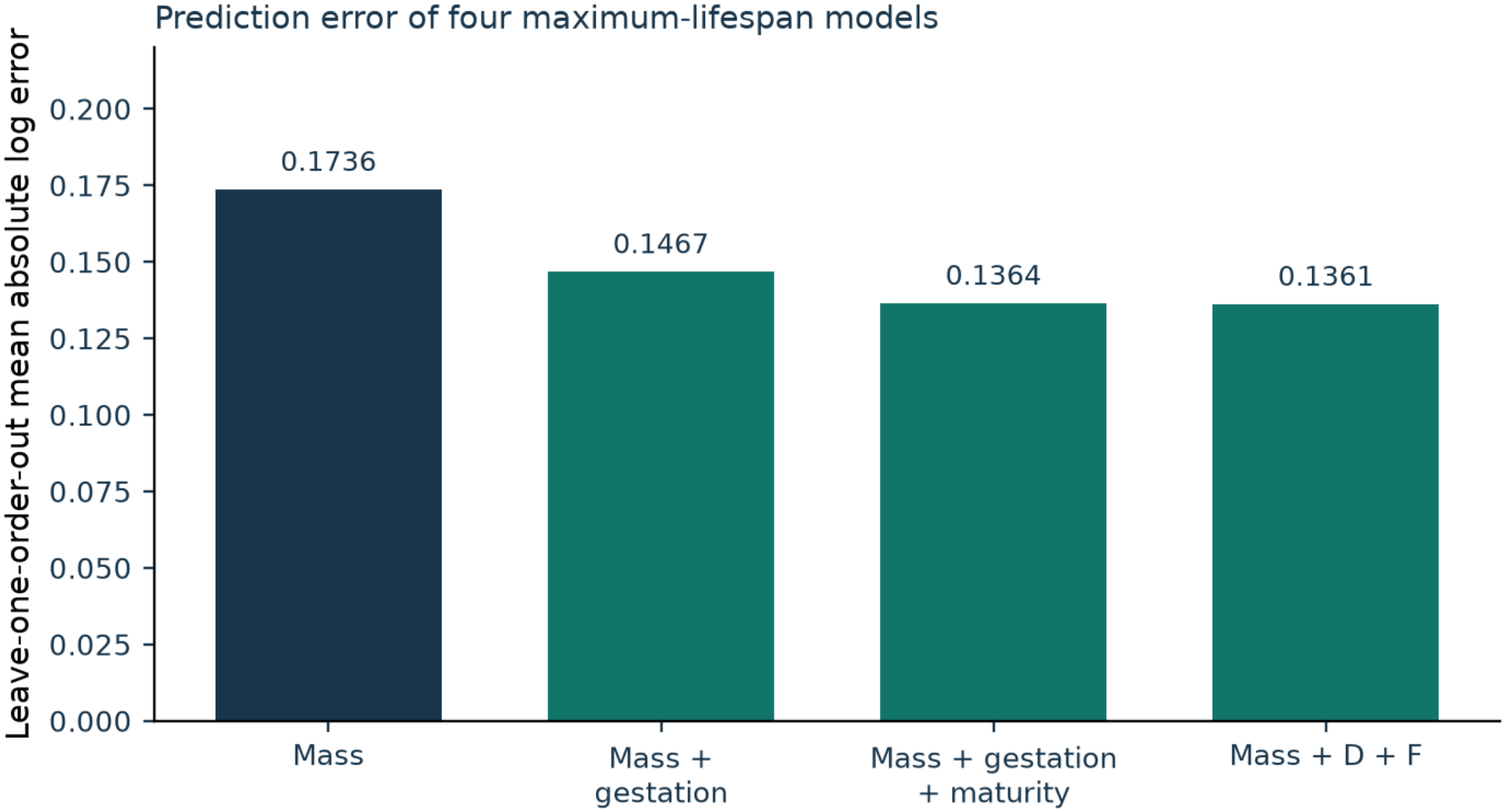
Leave-one-order-out mean absolute log10 errors for four maximum lifespan models, plotted from reported values without refitting.

The preferred parameterization offers essentially the same predictive accuracy as the gestation-and-maturity model. Its principal advantage is interpretive: it distinguishes total developmental duration from the allocation of time before and after birth. Adult mass remains informative. Prenatal fraction contributes more clearly to early-life phenotypes than to adult longevity, while total developmental duration is associated with both maximum lifespan and age-dependent mortality kinetics.

### 8.2. Developmental tempo and body size — A possible common upstream origin

Adult body size is not a property independent of development. It emerges from cell proliferation, tissue growth and morphogenesis. The familiar association between body size and lifespan therefore admits an alternative interpretation: both traits may partly reflect common upstream biological processes.

If interspecific differences in cellular kinetics persist from development into adulthood, developmental duration, adult size and the rate of ageing may be different manifestations of those differences. The contrast between cats and tigers motivates this possibility. When body size and developmental duration do not vary in parallel, lifespan need not track body size either.

This hypothesis does not imply that slower development necessarily produces a larger animal. Adult size depends on growth rate, duration and termination. The residual predictive contribution of mass could reflect unmeasured developmental characteristics or other independent mechanisms. The present analyses cannot distinguish these causal paths.

### 8.3. State at birth and adult ageing — Distinct routes to longevity

Greater maturity at birth may reduce exposure to early-life hazards without changing the subsequent rate of ageing. This possibility is consistent with the early-life predictive value of F, but the paired mortality analysis does not establish a difference between its associations with S and H. Age-specific mortality, causes of death and standardized developmental measurements are needed to test this explanation.

### 8.4. A common biological timescale — Testable predictions

Embryonic diapause provides a natural opportunity to distinguish elapsed calendar time from active developmental time. If developmental kinetics are the relevant determinant, accounting for developmental arrest should improve prediction of subsequent maturation and adult tissue turnover. A complementary test would measure embryonic hair follicle formation, adult follicle cycling and protein turnover in the same species, accounting for mass, phylogeny and other life-history traits.

**Figure 6.**
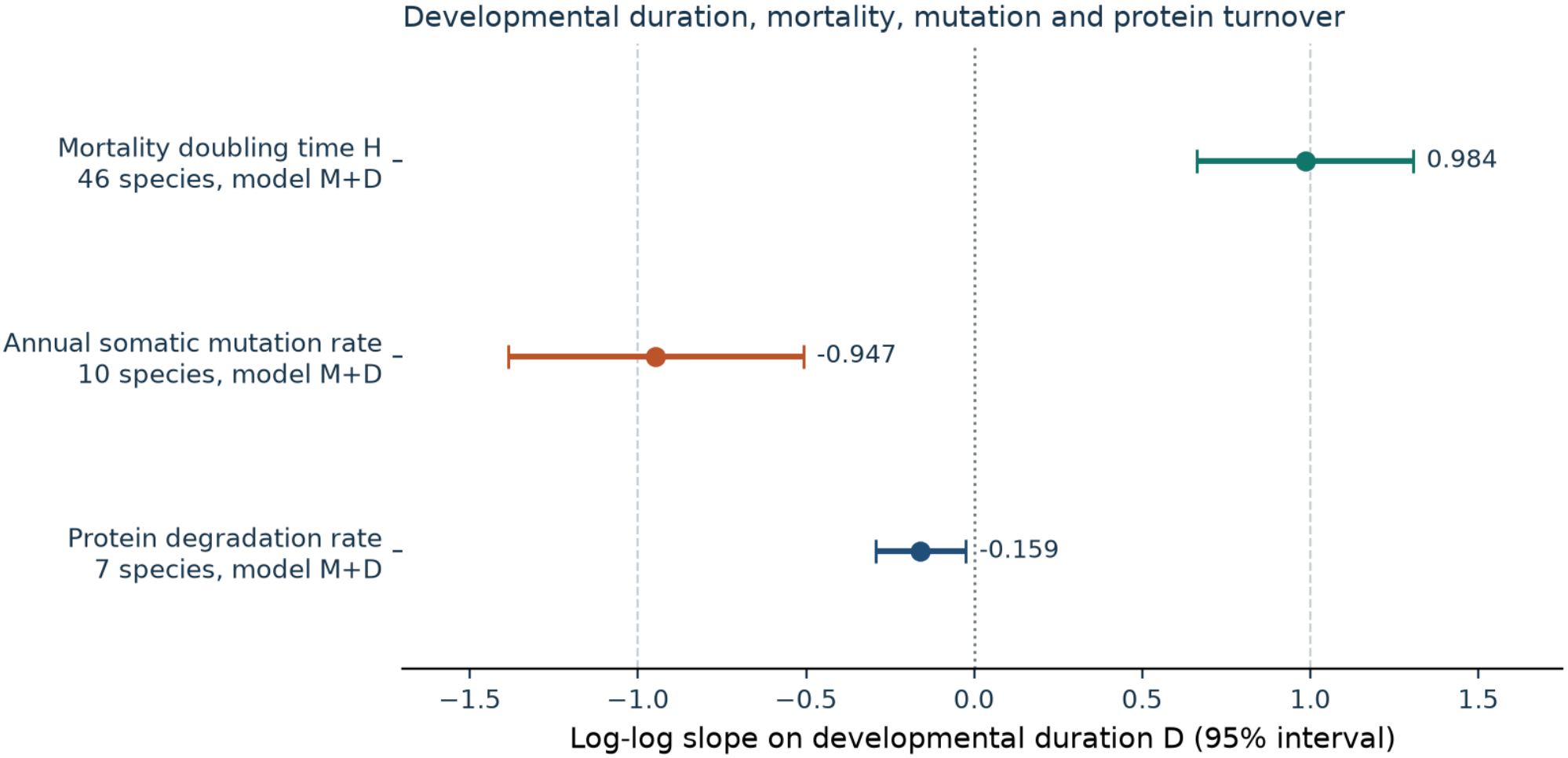
Slopes on developmental duration D, with 95% intervals. All three coefficients come from model M+D, which controls adult mass but not prenatal fraction. The samples contain 46, 10 and 7 species, respectively, and the estimates are not a direct test of one causal chain. The M+D+F slope of H on D is 0.972 (0.554–1.389) and is not plotted here.

In model M+D, the slope of D was 0.984 (0.663–1.305) for the mortality doubling time H, −0.947 (−1.385 to −0.509) for the annual somatic mutation rate, and −0.159 (−0.294 to −0.025) for protein degradation. If the annual somatic mutation rate is denoted μ, the point estimates are close to H ∝ D^0.984 and μ ∝ D^−0.947. This raises a possibility that warrants further test: H ∝ D and μ ∝ D^−1, so that development, mutation accumulation and ageing may share a common timescale. The present sample sizes, species overlap and phylogenetic sensitivity are not sufficient to establish that regularity.

### 8.5. Scope and limitations

The equations estimate species-level maximum recorded lifespan, not individual life expectancy. Observation intensity and captive conditions affect these records. Female maturity is an operational endpoint, and delayed implantation and asynchronous organ development limit the interpretation of D. F measures time allocation, not maternal energy investment. Molecular samples contain seven to ten species; the wild sample comprises 21 families, with 12 bovids. Exploratory endpoints were not adjusted for multiple testing. Held-out errors are aggregate performance measures, not calibrated prediction intervals for individual species. The comparative evidence does not establish a causal chain or a universal biological clock.

### 8.6. Conclusion

This study began with a question about body size and arrived at a question about biological time. The improvement in lifespan prediction obtained by extending gestation to a broader developmental interval suggests that the time required to form an organism contains information not fully captured by its size.

From the first embryonic division to organ formation and the continual renewal of adult tissues, life depends on ongoing cellular and molecular activity. If some of these processes share a kinetic basis across life stages, the duration of a life may begin to reveal itself while that life is still taking shape.

In *Blade Runner* (1982), this intuition finds a memorable expression:

*The light that burns twice as bright burns half as long*.

For biology, the metaphor leaves an open question: do the rates at which life takes shape and ultimately declines follow a common underlying principle?

## 9. Materials and methods

### 9.1. Variables and species selection

Gestation length (G) is measured in days and adult body mass (M) in grams. Female age at sexual maturity is expressed in years for regression models and converted to postnatal days (A) when calculating the interval from fertilization to maturity. Data were obtained from AnAge release 15 [5,6]. Eutherian species were retained if G, A, M and maximum lifespan were positive, lifespan record quality was acceptable or high, estimated adult lifespan was positive, and the scientific name matched the DNA-based mammalian phylogeny of Upham et al. [7]. The resulting sample comprised 644 species across 19 orders. The domestic-cat records used in the opening comparison come from the same database, but the species was excluded from this sample because its lifespan record is graded Questionable. Adult maximum lifespan was approximated by subtracting A/365.25 from maximum lifespan in years. This is a difference between species-level summary statistics, not a longitudinal estimate from a single cohort. Unadjusted maximum lifespan was also analysed.

### 9.2. Statistical analysis

Positive continuous variables were log10-transformed. Phylogenetic generalized least squares (PGLS) models were fitted on the maximum clade credibility tree, with regression coefficients and Pagel’s lambda estimated jointly by maximum likelihood [7,9]. Adult mass served as the baseline predictor. Gestation and, where appropriate, maturity age were added to this baseline. Reported intervals are two-sided 95% t intervals conditional on the tree and estimated lambda. Sensitivity analyses used 100 sampled phylogenies, lambda fixed at one, leave-one-family-out analyses and family-level resampling.

For held-out prediction, all species in an order or family were excluded together. Parameters were estimated using the remaining species, and predictions for the excluded group were based on fixed effects. Mean absolute log error was calculated within each group and averaged with equal weight across groups. Errors are comparable only within the same species sample. Comparisons across multiple endpoints are exploratory and were not adjusted for multiple testing.

### 9.3. Developmental and molecular data

Segmentation-clock periods and HES7 half-lives were taken from Lázaro et al. [12]. The linear coefficient of determination was calculated for the five species with a recorded end of organogenesis. Mutation rates were taken from Cagan et al. [10]. Within each individual, the median annual base-substitution rate across crypts was calculated, and the species value was the median of those individual medians. Records that required a related wild species or a domestic form as a proxy were excluded. Protein turnover rates were taken from Swovick et al. [11]. Positive degradation rates were aggregated by gene name, and the two bowhead-whale replicates were averaged with equal weight. The primary analysis used the 671 gene names measured in all seven species. A sensitivity analysis used every protein measured in each species.

### 9.4. Wild mortality

Wild life-table parameters were taken from supplementary dataset S3 of Lemaître et al. [4]. Subspecies were collapsed to species. Humans were excluded, as were the 15 species used earlier to fit AnAge mortality doubling times. The remaining records were intersected with the main sample, leaving 46 species in 21 families and 62 female wild populations. Where a species had more than one population, values were averaged on the log scale. The Siler model divides the hazard into a declining early-life term, a constant term and an exponentially increasing adult term. The exponent of the last term is b1, and the doubling time is H = ln(2)/b1, in years. H is not the doubling time of total mortality. S is the age at which survival falls to half among individuals that have reached the adult threshold defined in the original study. Paired regressions used S, H or S/H as Y in log Y = α + β1 log M + β2 log D + β3 log F + ε. The ratio regression tests the difference between the two slopes directly. This analysis was added after the 71-species results had been examined, and it does not propagate the joint uncertainty of the original parameter estimates.

## Data and code availability

This study reanalyses public species databases and supplementary datasets from published studies. The supplement is provided as 26_Supplement.zip and contains species-matching tables, fitted parameters, held-out prediction errors, plotting code, paired_species.csv, paired_fits.csv, dataset checksums and the order of execution. The analysis was not preregistered.

## Declarations

### Data and code

the analyses use the public databases named in the Methods. Derived tables, fitted parameters and plotting code are provided with the manuscript in 26_Supplement.zip. No separate public repository address is recorded.

