## Supplement for "Gestation and Longevity: A developmental model for predicting maximum lifespan in mammals": aging.py

```
"""Exploratory mortality-rate doubling time comparison."""
import numpy as np
import pandas as pd
from scipy.stats import t
import rebuild_macro_pgls as m


def main():
    mapping, tree = m.read_nexus_trees(m.MCC_PATH)[0]
    index = m.index_tree_tips(mapping)
    raw = m.add_flags(m.load_anage(), set(index))
    df = m.subset_frame(raw,'main').sort_values('binomial_tree').reset_index(drop=True)
    names = df.binomial_tree.tolist()
    tips = {index[n]:n for n in names}
    assert len(tips)==len(df)==644
    tree = m.prune_to_tips(tree,set(tips))
    m.rename_tips(tree,tips)
    cov = m.phylogenetic_covariance(tree,names)
    df['M']=df.log10_adult_weight_g
    g,a=df.gestation_days,df.female_maturity_days
    df['D']=np.log10(g+a)
    df['R']=np.log10(g/a)
    df['F']=np.log10(g/(g+a))
    assert np.allclose(df.D,df.log10_time_to_maturity_days)
    raw=pd.read_csv(m.ANAGE_PATH,sep='\t',dtype=str).set_index('HAGRID')
    df['G']=np.log10(g)
    df['A']=np.log10(a)
    df['Z']=np.log10(pd.to_numeric(df.hagrid.map(raw['MRDT (yrs)']),errors='coerce'))
    z=df.dropna(subset=['Z'])
    z[['binomial_anage','order','M','G','A','D','F','Z']].to_csv(m.OUT/'aging_species.csv',index=False)
    print(z.order.value_counts())
    fits,cv=[],[]
    for omit in [None,*sorted(z.order.unique())]:
        tr=z[z.order!=omit]
        te=z[z.order==omit]
        for model in ['M','MG','MA','MD','MDF']:
            X=m.design_matrix(tr,list(model))
            fit=m.pgls_fit(tr.Z.to_numpy(),X,cov[np.ix_(tr.index,tr.index)])
            for j,k in enumerate(model,1):
                h=t.ppf(.975,len(tr)-X.shape[1])*fit['se'][j]
                b=fit['beta'][j]
                fits.append([omit or 'none',model,k,b,b-h,b+h,fit['lambda']])
            for n,e in zip(te.binomial_anage,te.Z-m.design_matrix(te,list(model))@fit['beta']):
                cv.append([omit,n,model,abs(e)])
    f=pd.DataFrame(fits,columns='omit model term b low high lam'.split())
    c=pd.DataFrame(cv,columns='order species model mae'.split())
    assert len(c)==5*len(z) and not c.duplicated(['species','model']).any()
    print(f.query("term!='M' and omit in ['none','Rodentia']").round(3))
    print(c.groupby('model').mae.mean(),c.groupby(['order','model']).mae.mean().groupby('model').mean())
    f.to_csv(m.OUT/'aging_fits.csv',index=False)
    c.to_csv(m.OUT/'aging_cv.csv',index=False)


if __name__=='__main__':
    main()
```
