## Supplement for "Gestation and Longevity: A developmental model for predicting maximum lifespan in mammals": development.py

```
"""Total development duration and prenatal allocation. Run after gestation.py."""
import numpy as np
import pandas as pd
from scipy.stats import t
import rebuild_macro_pgls as m


def main():
    mapping, tree = m.read_nexus_trees(m.MCC_PATH)[0]
    index = m.index_tree_tips(mapping)
    raw = m.add_flags(m.load_anage(), set(index))
    df = m.subset_frame(raw,'main').sort_values('binomial_tree').reset_index(drop=True)
    names = df.binomial_tree.tolist()
    tips = {index[n]:n for n in names}
    assert len(tips)==len(df)==644
    tree = m.prune_to_tips(tree,set(tips))
    m.rename_tips(tree,tips)
    cov = m.phylogenetic_covariance(tree,names)
    df['M']=df.log10_adult_weight_g
    g,a=df.gestation_days,df.female_maturity_days
    df['D']=np.log10(g+a)
    df['R']=np.log10(g/a)
    df['F']=np.log10(g/(g+a))
    assert np.allclose(df.D,df.log10_time_to_maturity_days)
    print('prenatal fraction', (g/(g+a)).quantile([.1,.5,.9]))
    old=pd.read_csv(m.OUT/'gestation_predictions.csv')
    old=old[(old.controls=='base') & old.y.isin(['Y','T'])]
    fits,rows=[],[]
    for order in [None,*sorted(df.order.unique())]:
        train=(df.order!=order).to_numpy()
        V=cov[np.ix_(train,train)]
        for y,col in [('Y','log10_adult_lifespan'),('T','log10_max_longevity')]:
            for model in ['MD','MDR','MDF']:
                X=m.design_matrix(df,list(model))
                fit=m.pgls_fit(df.loc[train,col].to_numpy(),X[train],V)
                for i,k in enumerate(['const']+list(model)):
                    b=fit['beta'][i]
                    h=t.ppf(.975,fit['n']-fit['k'])*fit['se'][i]
                    fits.append([order or 'none',y,model,fit['aic'],k,b,b-h,b+h])
                for name,actual,p in zip(df.binomial_anage[~train],df.loc[~train,col],X[~train]@fit['beta']):
                    rows.append(['base',order,name,y,model,actual,p,abs(actual-p)])
    f=pd.DataFrame(fits,columns='excluded y model aic term beta low high'.split())
    f.to_csv(m.OUT/'development_fits.csv',index=False)
    print(f.query("excluded=='none' and term in ['D','R','F']").round(5).to_string(index=False))
    p=pd.concat([old,pd.DataFrame(rows,columns=old.columns)],ignore_index=True)
    assert len(p)==644*14 and not p.duplicated(['species','y','model']).any()
    assert p.groupby(['species','y']).actual.std().max()<1e-10
    p.to_csv(m.OUT/'development_predictions.csv',index=False)
    by=p.groupby(['y','order','model']).error.mean().unstack()
    by.to_csv(m.OUT/'development_orders.csv')
    print(by.groupby(level=0).mean().to_string(),p.groupby(['y','model']).error.mean().unstack().to_string())
    print(by.lt(by.MD,axis=0).groupby(level=0).sum())
    print(f.query("excluded!='none' and term=='R'").groupby('y').beta.agg(['min','max']))


if __name__=='__main__':
    main()
```
