## Supplement for "Gestation and Longevity: A developmental model for predicting maximum lifespan in mammals": duration_checks.py

```
"""Duration and prenatal fraction on common cohorts."""
import numpy as np
import pandas as pd
from scipy.stats import t
import rebuild_macro_pgls as m


def main():
    mapping, tree = m.read_nexus_trees(m.MCC_PATH)[0]
    index = m.index_tree_tips(mapping)
    raw = m.add_flags(m.load_anage(), set(index))
    df = m.subset_frame(raw,'main').sort_values('binomial_tree').reset_index(drop=True)
    names = df.binomial_tree.tolist()
    tips = {index[n]:n for n in names}
    assert len(tips)==len(df)==644
    tree = m.prune_to_tips(tree,set(tips))
    m.rename_tips(tree,tips)
    cov = m.phylogenetic_covariance(tree,names)
    extra = pd.read_csv(m.ANAGE_PATH,sep='\t',dtype=str).set_index('HAGRID')
    for k,col in dict(B='Birth weight (g)',L='Litter/Clutch size',W='Weaning (days)').items():
        vals = pd.to_numeric(df.hagrid.map(extra[col]), errors='coerce')
        df[k] = np.log10(vals.where(vals>0))
    for k,col in dict(M='adult_weight_g',G='gestation',A='female_maturity_years',
                      Y='adult_lifespan',T='max_longevity').items():
        df[k] = df['log10_'+col]
    df['D']=df.log10_time_to_maturity_days
    df['F']=df.G-df.D
    rows=[]
    for cohort,controls in [('',''),('BL',''),('BL','B'),('BL','L'),('BL','BL')]:
        keep=df[list(cohort)].notna().all(axis=1)
        for y in ['Y','T']:
            terms=list('MDF'+controls)
            X=m.design_matrix(df,terms)
            fit=m.pgls_fit(df.loc[keep,y].to_numpy(),X[keep],cov[np.ix_(keep,keep)])
            for i,k in enumerate(terms,1):
                b=fit['beta'][i]
                h=t.ppf(.975,fit['n']-fit['k'])*fit['se'][i]
                rows.append([sum(keep),controls or 'none',y,k,b,b-h,b+h])
    r=pd.DataFrame(rows,columns='n controls y term beta low high'.split())
    print(r[r.term=='F'].round(4))
    r.to_csv(m.OUT/'duration_checks.csv',index=False)
    f=pd.read_csv(m.OUT/'development_fits.csv')
    print(f.query("term=='F' and excluded!='none'").groupby('y').beta.agg(['min','max']))


if __name__=='__main__':
    main()
```
