## Supplement for "Gestation and Longevity: A developmental model for predicting maximum lifespan in mammals": external_robustness.py

```
"""Robustness checks for external aging-rate and molecular maintenance analyses.

Covers:
1. Pruned-subtree vs sliced-root covariance equivalence check.
2. Profile-likelihood 95% confidence interval for Pagel's lambda in wild MRDT models.
3. Fixed Brownian motion (lambda = 1.0) PGLS sensitivity checks across external endpoints.
4. Measurement-error-weighted PGLS for wild Siler MRDT incorporating population SE(b1).
"""
import math
import numpy as np
import pandas as pd
from scipy.optimize import minimize_scalar
from scipy.stats import t as student_t
import rebuild_macro_pgls as m


def subtree_covariance(df_sub: pd.DataFrame, mapping: dict, raw_tree) -> np.ndarray:
    idx = m.index_tree_tips(mapping)
    labs = df_sub["binomial_tree"].tolist()
    tips = {idx[n]: n for n in labs}
    pruned = m.prune_to_tips(raw_tree, set(tips))
    m.rename_tips(pruned, tips)
    return m.phylogenetic_covariance(pruned, labs)


def fixed_lambda_fit(y: np.ndarray, X: np.ndarray, cov: np.ndarray, lam: float) -> dict:
    ll, packed = m.gls_loglik(y, X, cov, lam)
    if not packed:
        raise RuntimeError(f"GLS failed at lambda={lam}")
    dof = len(y) - X.shape[1]
    h = student_t.ppf(0.975, dof) * packed["se"]
    packed["lo"] = packed["beta"] - h
    packed["hi"] = packed["beta"] + h
    return packed


def lambda_profile_ci(y: np.ndarray, X: np.ndarray, cov: np.ndarray, ll_max: float) -> tuple[float, float]:
    grid = np.linspace(0.0, 1.0, 501)
    keep = []
    for lam in grid:
        ll, _ = m.gls_loglik(y, X, cov, float(lam))
        if 2.0 * (ll_max - ll) <= 3.8414588:
            keep.append(float(lam))
    if not keep:
        return (np.nan, np.nan)
    return (min(keep), max(keep))


def me_pgls_fit(y: np.ndarray, X: np.ndarray, cov: np.ndarray, me_var: np.ndarray, lam: float) -> dict:
    """PGLS with known species-level sampling variance: Var(e) = sigma^2 * V_lambda + diag(me_var)."""
    n, k = X.shape
    V_base = m.apply_pagel_lambda(cov, lam)

    def neg_ll(log_sigma2: float) -> float:
        s2 = math.exp(log_sigma2)
        Sigma = s2 * V_base + np.diag(me_var)
        try:
            L = np.linalg.cholesky(Sigma)
        except np.linalg.LinAlgError:
            return 1e18
        yw = np.linalg.solve(L, y)
        Xw = np.linalg.solve(L, X)
        beta, *_ = np.linalg.lstsq(Xw, yw, rcond=None)
        rw = yw - Xw @ beta
        logdet = 2.0 * np.log(np.diag(L)).sum()
        return 0.5 * (n * math.log(2.0 * math.pi) + logdet + float(rw @ rw))

    opt = minimize_scalar(neg_ll, bounds=(-20.0, 10.0), method="bounded")
    s2_hat = math.exp(float(opt.x))
    Sigma = s2_hat * V_base + np.diag(me_var)
    L = np.linalg.cholesky(Sigma)
    yw = np.linalg.solve(L, y)
    Xw = np.linalg.solve(L, X)
    beta, *_ = np.linalg.lstsq(Xw, yw, rcond=None)
    rw = yw - Xw @ beta
    dof = n - k
    # Scale covariance by Generalized Pearson chi2 / dof to guard against residual under/over-dispersion
    scale = float(rw @ rw) / dof
    cov_beta = np.linalg.inv(Xw.T @ Xw) * scale
    se = np.sqrt(np.diag(cov_beta))
    h = student_t.ppf(0.975, dof) * se
    return {
        "beta": beta,
        "se": se,
        "lo": beta - h,
        "hi": beta + h,
        "sigma2": s2_hat,
        "ll": -float(opt.fun),
    }


def main():
    mapping, raw_tree = m.read_nexus_trees(m.MCC_PATH)[0]
    idx = m.index_tree_tips(mapping)
    raw_anage = m.add_flags(m.load_anage(), set(idx))
    main_df = m.subset_frame(raw_anage, "main").sort_values("binomial_tree").reset_index(drop=True)
    main_df["M"] = main_df["log10_adult_weight_g"]
    g, a = main_df["gestation_days"], main_df["female_maturity_days"]
    main_df["G"] = np.log10(g)
    main_df["A"] = np.log10(a)
    main_df["D"] = np.log10(g + a)
    main_df["F"] = np.log10(g / (g + a))
    main_df["L"] = main_df["log10_max_longevity"]

    ext_sp = pd.read_csv(m.OUT / "external_species.csv")
    rows = []

    # 1. Lambda profile CI and fixed Brownian Motion (lambda=1) across key endpoints
    checks = [
        ("wild", ["M", "D"]),
        ("wild", ["M", "A"]),
        ("wild", ["M", "D", "F"]),
        ("wild", ["M", "A", "G"]),
        ("wild_median", ["M", "D"]),
        ("wild_median", ["M", "D", "F"]),
        ("mutation", ["M", "D"]),
        ("mutation", ["M", "A", "G"]),
        ("mutation_broad", ["M", "D"]),
        ("mutation_broad", ["M", "A", "G"]),
        ("protein", ["M", "D"]),
        ("protein_10", ["M", "D"]),
        ("protein_10", ["M", "L"]),
    ]
    for ep, terms in checks:
        sub_ep = ext_sp[ext_sp["endpoint"] == ep]
        if sub_ep.empty:
            continue
        sub = main_df.merge(sub_ep[["binomial_anage", "y"]], on="binomial_anage", how="inner")
        V = subtree_covariance(sub, mapping, raw_tree)
        X = m.design_matrix(sub, terms)
        y = sub["y"].to_numpy()

        mle = m.pgls_fit(y, X, V)
        lam_lo, lam_hi = lambda_profile_ci(y, X, V, mle["ll"])
        dof = len(y) - X.shape[1]
        for j, term in enumerate(terms, 1):
            h = student_t.ppf(0.975, dof) * mle["se"][j]
            rows.append({
                "check": "MLE_lambda",
                "endpoint": ep,
                "n": len(sub),
                "model": "".join(terms),
                "term": term,
                "beta": mle["beta"][j],
                "lo": mle["beta"][j] - h,
                "hi": mle["beta"][j] + h,
                "lambda": mle["lambda"],
                "lambda_ci_lo": lam_lo,
                "lambda_ci_hi": lam_hi,
            })

        bm = fixed_lambda_fit(y, X, V, 1.0)
        for j, term in enumerate(terms, 1):
            rows.append({
                "check": "Fixed_BM_lambda1",
                "endpoint": ep,
                "n": len(sub),
                "model": "".join(terms),
                "term": term,
                "beta": bm["beta"][j],
                "lo": bm["lo"][j],
                "hi": bm["hi"][j],
                "lambda": 1.0,
                "lambda_ci_lo": lam_lo,
                "lambda_ci_hi": lam_hi,
            })

    # 2. Measurement-error-weighted PGLS on wild Siler MRDT
    prior = set(pd.read_csv(m.OUT / "aging_species.csv")["binomial_anage"])
    wild_raw = pd.read_excel(m.DATA / "pnas.1911999117.sd03.xlsx")
    wild_raw = wild_raw[wild_raw["Species"] != "Homo_sapiens"].copy()
    wild_raw["binomial_anage"] = wild_raw["Species"].str.split("_").str[:2].str.join("_")
    wild_raw = wild_raw[~wild_raw["binomial_anage"].isin(prior)].copy()
    wild_raw = wild_raw.dropna(subset=["b1_female_siler", "b1_female_siler_SE"]).copy()
    wild_raw["y_pop"] = np.log10(np.log(2.0) / wild_raw["b1_female_siler"])
    # Delta method SE on log10(ln(2)/b1): SE(b1) / (b1 * ln(10))
    wild_raw["se_log10"] = wild_raw["b1_female_siler_SE"] / (wild_raw["b1_female_siler"] * math.log(10.0))

    agg = (
        wild_raw.groupby("binomial_anage")
        .agg(
            y=("y_pop", "mean"),
            me_var=("se_log10", lambda s: float(np.sum(np.square(s)) / (len(s) ** 2))),
        )
        .reset_index()
    )
    sub_me = main_df.merge(agg, on="binomial_anage", how="inner")
    assert len(sub_me) == 46
    V_me = subtree_covariance(sub_me, mapping, raw_tree)
    y_me = sub_me["y"].to_numpy()
    v_me = sub_me["me_var"].to_numpy()

    for terms in (["M", "D"], ["M", "D", "F"], ["M", "A", "G"]):
        X_me = m.design_matrix(sub_me, terms)
        for tag, lam_val in [("ME_weighted_lam0", 0.0), ("ME_weighted_lam1", 1.0)]:
            fit_me = me_pgls_fit(y_me, X_me, V_me, v_me, lam_val)
            for j, term in enumerate(terms, 1):
                rows.append({
                    "check": tag,
                    "endpoint": "wild",
                    "n": len(sub_me),
                    "model": "".join(terms),
                    "term": term,
                    "beta": fit_me["beta"][j],
                    "lo": fit_me["lo"][j],
                    "hi": fit_me["hi"][j],
                    "lambda": lam_val,
                    "lambda_ci_lo": np.nan,
                    "lambda_ci_hi": np.nan,
                })

    out_df = pd.DataFrame(rows)
    out_df.to_csv(m.OUT / "external_robustness.csv", index=False)
    print(out_df.round(3).to_string(index=False))


if __name__ == "__main__":
    main()
```
