## Supplement for "Gestation and Longevity: A developmental model for predicting maximum lifespan in mammals": eye.py

```
"""Eye-opening timing and frozen cross-database predictions."""
import numpy as np
import pandas as pd
from scipy.stats import t
import rebuild_macro_pgls as m


def main():
    mapping, tree = m.read_nexus_trees(m.MCC_PATH)[0]
    index = m.index_tree_tips(mapping)
    raw = m.add_flags(m.load_anage(), set(index))
    df = m.subset_frame(raw,'main').sort_values('binomial_tree').reset_index(drop=True)
    names = df.binomial_tree.tolist()
    tips = {index[n]:n for n in names}
    assert len(tips)==len(df)==644
    tree = m.prune_to_tips(tree,set(tips))
    m.rename_tips(tree,tips)
    cov = m.phylogenetic_covariance(tree,names)
    df['M']=df.log10_adult_weight_g
    g,a=df.gestation_days,df.female_maturity_days
    df['D']=np.log10(g+a)
    df['R']=np.log10(g/a)
    df['F']=np.log10(g/(g+a))
    assert np.allclose(df.D,df.log10_time_to_maturity_days)
    df['G']=np.log10(g)
    df['A']=np.log10(a/365.25)
    df['T']=df.log10_max_longevity
    df['Y']=df.log10_adult_lifespan
    pan=pd.read_csv(m.DATA/'PanTHERIA_1-0_WR05_Aug2008.txt',sep='\t',encoding='latin1',na_values=[-999])
    pan.index=pan.MSW05_Binomial.str.replace(' ','_')
    assert pan.index.is_unique and len(pan)==5416
    df['days']=df.binomial_anage.map(pan['2-1_AgeatEyeOpening_d'])
    df['E']=np.log10(1+df.days)
    birth=pd.read_csv(m.ANAGE_PATH,sep='\t',dtype=str).set_index('HAGRID')
    for k,field in [('B','Birth weight (g)'),('L','Litter/Clutch size')]:
        df[k]=np.log10(pd.to_numeric(df.hagrid.map(birth[field]),errors='coerce'))
    eye=df[df.days>=0]
    eye[['binomial_anage','order','family','days','M','D','F','Y','T','B','L']].to_csv(m.OUT/'eye_species.csv',index=False)
    print(len(eye),sum(eye.days==0),eye.order.nunique())
    checks=[]
    for group,z in [('positive',eye[eye.days>0]),('two_orders',eye[eye.order.isin(['Rodentia','Carnivora'])])]:
        z=z.copy()
        z['J']=(z.order=='Rodentia').astype(float)
        for term in 'MDFE':
            z[term+'x']=z.J*z[term]
        for y,terms in ([('E',list('MDF'))] if group=='positive' else [(q,list('MDFEJ')+['Mx','Dx','Fx','Ex']) for q in ['Y','T']]):
            for omit in [None,*z.family.unique()]:
                sub=z[z.family!=omit]
                X=m.design_matrix(sub,terms)
                assert np.linalg.matrix_rank(X)==X.shape[1]
                fit=m.pgls_fit(sub[y].to_numpy(),X,cov[np.ix_(sub.index,sub.index)])
                b=fit['beta'][-1]
                h=t.ppf(.975,len(sub)-X.shape[1])*fit['se'][-1]
                checks.append([group,y,omit or 'none',len(sub),terms[-1],b,b-h,b+h])
    c=pd.DataFrame(checks,columns='group y omitted n term b low high'.split())
    c.to_csv(m.OUT/'eye_checks.csv',index=False)
    print(c[c.omitted=='none'],c.groupby('y').b.agg(['min','max']))
    cv=[]
    for order in eye.order.unique():
        tr=eye[eye.order!=order]
        te=eye[eye.order==order]
        for spec in ['MD','MDF']:
            fit=m.pgls_fit(tr.E.to_numpy(),m.design_matrix(tr,list(spec)),cov[np.ix_(tr.index,tr.index)])
            err=abs(te.E-m.design_matrix(te,list(spec))@fit['beta'])
            cv.append([order,spec,len(te),err.mean()])
    cv=pd.DataFrame(cv,columns='order model n mae'.split())
    cv.to_csv(m.OUT/'eye_cv.csv',index=False)
    print(cv.groupby('model').mae.mean(),cv.assign(total=cv.n*cv.mae).groupby('model').total.sum()/len(eye))
    results=[]
    for group in ['all','BL','Carnivora','Rodentia','other']:
        sub={'all':eye,'BL':eye.dropna(subset=['B','L']),'other':eye[~eye.order.isin(['Carnivora','Rodentia'])]}.get(group,eye[eye.order==group])
        V=cov[np.ix_(sub.index,sub.index)]
        for y,model in [('E','MDF'),('Y','MDF'),('Y','MDFE'),('T','MDFE')]:
            for extra in (['','BL'] if group=='BL' else ['']):
                terms=list(model+extra)
                fit=m.pgls_fit(sub[y].to_numpy(),m.design_matrix(sub,terms),V)
                for i,k in enumerate(terms,1):
                    b=fit['beta'][i]
                    h=t.ppf(.975,fit['n']-fit['k'])*fit['se'][i]
                    results.append([group,len(sub),y,model+extra,k,b,b-h,b+h,fit['aic']])
    r=pd.DataFrame(results,columns='group n y model term beta lo hi aic'.split())
    r.to_csv(m.OUT/'eye_fits.csv',index=False)
    print(r.query("(y=='E' and term=='F') or (y=='Y' and term=='E')").round(3).to_string(index=False))
    ext=pan[~pan.MSW05_Order.isin(m.NON_EUTHERIAN_ORDERS) &
            ~pan.index.isin(set(names)|set(df.binomial_anage))].copy()
    cols=['5-1_AdultBodyMass_g','9-1_GestationLen_d','23-1_SexualMaturityAge_d','17-1_MaxLongevity_m']
    ext=ext[(ext[cols]>0).all(axis=1)].copy()
    mass,gest,age,months=ext[cols].to_numpy().T
    ext['M'],ext['G'],ext['A']=np.log10(mass),np.log10(gest),np.log10(age/365.25)
    ext['D'],ext['F']=np.log10(gest+age),np.log10(gest/(gest+age))
    ext['T']=np.log10(months/12)
    ext['new_genus']=~ext.MSW05_Genus.isin(df.genus)
    ext['tree_match']=ext.index.isin(index)
    output=ext[['MSW05_Order','new_genus','tree_match','T']+cols].copy()
    for model in ['M','MG','MA','MD','MDF','MGA']:
        fit=m.pgls_fit(df['T'].to_numpy(),m.design_matrix(df,list(model)),cov)
        output[model]=m.design_matrix(ext,list(model))@fit['beta']
    output.to_csv(m.OUT/'transfer.csv')
    rows=[]
    for label,z in [('all',output),('tree',output[output.tree_match]),('new_genus',output[output.new_genus])]:
        errors=z[['M','MG','MA','MD','MDF','MGA']].sub(z['T'],axis=0).abs()
        by=errors.groupby(z.MSW05_Order).mean()
        if label=='all': by.to_csv(m.OUT/'transfer_orders.csv')
        for key in by:
            rows.append([label,len(z),len(by),key,errors[key].mean(),by[key].mean(),(by[key]<by.MD).sum()])
    s=pd.DataFrame(rows,columns='group n orders model species_mae order_mae orders_better_than_MD'.split())
    print(s.round(4).to_string(index=False))
    s.to_csv(m.OUT/'transfer_summary.csv',index=False)


if __name__=='__main__':
    main()
```
