## Supplement for "Gestation and Longevity: A developmental model for predicting maximum lifespan in mammals": figure5_errors.py

```
"""Figure 5: leave-one-order-out errors read from development_orders.csv."""
from pathlib import Path

import matplotlib
import pandas as pd

matplotlib.use("Agg")
from matplotlib import pyplot as plt
from matplotlib.font_manager import FontProperties

from zh_font import zh_font

ROOT = Path(__file__).resolve().parents[1]
OUT = ROOT / "analysis" / "figures"
NAVY, TEAL = "#18354b", "#117669"
LABELS = {
    "zh": {
        "font": zh_font(10),
        "models": ["体重", "体重与孕期", "体重、孕期与\n性成熟年龄", "体重、D与F"],
        "ylabel": "整目留出平均绝对对数误差",
        "title": "四种最大寿命模型的预测误差",
        "file": "figure5_zh.png",
    },
    "en": {
        "font": FontProperties(size=10),
        "models": ["Mass", "Mass +\ngestation", "Mass + gestation\n+ maturity", "Mass + D + F"],
        "ylabel": "Leave-one-order-out mean absolute log error",
        "title": "Prediction error of four maximum-lifespan models",
        "file": "figure5_en.png",
    },
}


def load_errors():
    orders = pd.read_csv(ROOT / "analysis" / "output" / "development_orders.csv")
    sub = orders[orders.y == "T"]
    return [round(float(sub[col].mean()), 4) for col in ["M", "MG", "MGA", "MDF"]]


def draw(lang, errors):
    spec = LABELS[lang]
    font = spec["font"]
    fig, ax = plt.subplots(figsize=(6.6, 3.6), layout="constrained")
    bars = ax.bar(range(4), errors, color=[NAVY, TEAL, TEAL, TEAL], width=0.68)
    ax.set_xticks(range(4), spec["models"], fontproperties=font)
    ax.set_ylabel(spec["ylabel"], fontproperties=font)
    ax.set_ylim(0, 0.22)
    ax.set_title(spec["title"], loc="left", fontproperties=font, color=NAVY)
    ax.spines[["right", "top"]].set_visible(False)
    ax.tick_params(labelsize=9, colors=NAVY)
    for bar, value in zip(bars, errors):
        ax.text(
            bar.get_x() + bar.get_width() / 2,
            value + 0.004,
            f"{value:.4f}",
            ha="center",
            va="bottom",
            fontsize=8.5,
            color=NAVY,
        )
    fig.savefig(OUT / spec["file"], dpi=210)
    plt.close(fig)


def main():
    OUT.mkdir(parents=True, exist_ok=True)
    errors = load_errors()
    draw("zh", errors)
    draw("en", errors)


if __name__ == "__main__":
    main()
```
