## Supplement for "Gestation and Longevity: A developmental model for predicting maximum lifespan in mammals": figure6_forest.py

```
"""Forest plot of developmental-duration slopes read from external_fits.csv."""
from pathlib import Path

import matplotlib
import pandas as pd

matplotlib.use("Agg")
from matplotlib import pyplot as plt
from matplotlib.font_manager import FontProperties

from zh_font import zh_font

ROOT = Path(__file__).resolve().parents[1]
OUT = ROOT / "analysis" / "figures"
NAVY = "#18354b"
SPECS = [
    ("wild", 46, "#117669"),
    ("mutation", 10, "#bb542a"),
    ("protein", 7, "#1f4e79"),
]
LABELS = {
    "zh": {
        "font": zh_font(10),
        "yticks": [
            "死亡率倍增时间 H\n46 种，模型 M+D",
            "体细胞年突变率 μ\n10 种，模型 M+D",
            "蛋白质降解速率\n7 种，模型 M+D",
        ],
        "xlabel": "发育时长 D 的对数斜率（95% 区间）",
        "title": "发育时长与死亡率、突变率和蛋白降解",
        "file": "figure6_zh.png",
    },
    "en": {
        "font": FontProperties(size=10),
        "yticks": [
            "Mortality doubling time H\n46 species, model M+D",
            "Annual somatic mutation rate\n10 species, model M+D",
            "Protein degradation rate\n7 species, model M+D",
        ],
        "xlabel": "Log-log slope on developmental duration D (95% interval)",
        "title": "Developmental duration, mortality, mutation and protein turnover",
        "file": "figure6_en.png",
    },
}


def load_rows():
    fits = pd.read_csv(ROOT / "analysis" / "output" / "external_fits.csv")
    rows = []
    for endpoint, n, color in SPECS:
        hit = fits[
            (fits.endpoint == endpoint)
            & (fits.omitted == "none")
            & (fits.n == n)
            & (fits.model == "MD")
            & (fits.term == "D")
        ]
        if len(hit) != 1:
            raise SystemExit(f"expected one MD slope for {endpoint}, found {len(hit)}")
        row = hit.iloc[0]
        rows.append((float(row.beta), float(row.lo), float(row.hi), color))
    return rows


def draw(lang, rows):
    spec = LABELS[lang]
    font = spec["font"]
    fig, ax = plt.subplots(figsize=(7.6, 3.7), layout="constrained")
    ax.axvline(0, color="#737e86", lw=1, ls=":")
    ax.axvline(1, color="#c5ced4", lw=0.8, ls="--")
    ax.axvline(-1, color="#c5ced4", lw=0.8, ls="--")
    for i, (beta, lo, hi, color) in enumerate(rows):
        y = 2 - i
        ax.errorbar(beta, y, xerr=[[beta - lo], [hi - beta]], fmt="o", color=color, capsize=4, lw=2)
        ax.text(min(hi + 0.04, 1.42), y, f"{beta:.3f}", va="center", fontsize=8.5, color=NAVY)
    ax.set_yticks([2, 1, 0], spec["yticks"], fontproperties=font)
    ax.set_ylim(-0.6, 2.6)
    ax.set_xlim(-1.7, 1.75)
    ax.set_xlabel(spec["xlabel"], fontproperties=font)
    ax.set_title(spec["title"], loc="left", fontproperties=font, color=NAVY)
    ax.spines[["right", "top", "left"]].set_visible(False)
    ax.tick_params(labelsize=9, colors=NAVY)
    fig.savefig(OUT / spec["file"], dpi=210)
    plt.close(fig)


def main():
    OUT.mkdir(parents=True, exist_ok=True)
    rows = load_rows()
    draw("zh", rows)
    draw("en", rows)


if __name__ == "__main__":
    main()
```
