## Supplement for "Gestation and Longevity: A developmental model for predicting maximum lifespan in mammals": gestation.py

```
"""Gestation-first nested comparisons. Fixed effects only for unseen orders."""
import numpy as np
import pandas as pd
from scipy.stats import t
import rebuild_macro_pgls as m


def main():
    mapping, tree = m.read_nexus_trees(m.MCC_PATH)[0]
    index = m.index_tree_tips(mapping)
    raw = m.add_flags(m.load_anage(), set(index))
    df = m.subset_frame(raw,'main').sort_values('binomial_tree').reset_index(drop=True)
    names = df.binomial_tree.tolist()
    tips = {index[n]:n for n in names}
    assert len(tips)==len(df)==644
    tree = m.prune_to_tips(tree,set(tips))
    m.rename_tips(tree,tips)
    cov = m.phylogenetic_covariance(tree,names)
    extra = pd.read_csv(m.ANAGE_PATH,sep='\t',dtype=str).set_index('HAGRID')
    for k,col in dict(B='Birth weight (g)',L='Litter/Clutch size',W='Weaning (days)').items():
        vals = pd.to_numeric(df.hagrid.map(extra[col]), errors='coerce')
        df[k] = np.log10(vals.where(vals>0))
    for k,col in dict(M='adult_weight_g',G='gestation',A='female_maturity_years',
                      Y='adult_lifespan',T='max_longevity').items():
        df[k] = df['log10_'+col]
    fits, preds = [], []
    for cohort,controls in [('', ''), ('L','L'), ('BL','BL'), ('BLW','BLW'),
                            ('BL',''), ('BL','B'), ('BL','L'),
                            ('BLW',''), ('BLW','BL'), ('BLW','W')]:
        label = (controls or 'base') if cohort == controls else cohort+'_'+(controls or 'base')
        keep = df[list(cohort)].notna().all(axis=1)
        data = df[keep]
        for order in [None,*sorted(data.order.unique())]:
            if order and label not in ('base','BL','BL_base'):
                continue
            train = keep & (df.order!=order)
            test = keep & ~train
            V = cov[np.ix_(train,train)]
            for y in 'AYT':
                for spec in (['M','MG'] if y=='A' else ['M','MG','MA','MGA']):
                    terms = list(spec+controls)
                    X = m.design_matrix(df,terms)
                    fit = m.pgls_fit(df.loc[train,y].to_numpy(),X[train],V)
                    if not order:
                        for i,k in enumerate(['const']+terms):
                            b,se = fit['beta'][i],fit['se'][i]
                            h = t.ppf(.975,fit['n']-fit['k'])*se
                            fits.append([label,len(data),y,spec,fit['aic'],k,b,b-h,b+h])
                    else:
                        for name,actual,p in zip(df.loc[test,'binomial_anage'],df.loc[test,y],X[test]@fit['beta']):
                            preds.append([label,order,name,y,spec,actual,p,abs(actual-p)])
    f = pd.DataFrame(fits,columns='controls n y model aic term beta low high'.split())
    f.to_csv(m.OUT/'gestation_fits.csv',index=False)
    p = pd.DataFrame(preds,columns='controls order species y model actual prediction error'.split())
    assert not p.duplicated(['controls','species','y','model']).any()
    assert np.isfinite(p.error).all() and len(p)==10*(644+2*df[['B','L']].dropna().shape[0])
    p.to_csv(m.OUT/'gestation_predictions.csv',index=False)
    keys = ['controls','y','model']
    by = p.groupby(keys+['order']).error.mean()
    by.to_csv(m.OUT/'gestation_orders.csv')
    summary = pd.concat([p.groupby(keys).error.mean(),by.groupby(level=keys).mean()],axis=1)
    summary.columns=['species_mae','order_mae']
    summary.to_csv(m.OUT/'gestation_summary.csv')
    print(summary)
    print(f.query("term=='G' or (term=='A' and model=='MGA')").round(4).to_string(index=False))


if __name__=='__main__':
    main()
```
