## Supplement for "Gestation and Longevity: A developmental model for predicting maximum lifespan in mammals": gestation_figure.py

```
from pathlib import Path
import pandas as pd
import matplotlib
matplotlib.use('Agg')
from matplotlib import pyplot as plt
from matplotlib.font_manager import FontProperties
from zh_font import zh_font
root=Path(__file__).resolve().parents[1]
d=pd.read_csv(root/'07_主分析样本.csv').set_index('binomial_anage')
assert len(d)==644
s=d.loc[['Cavia_porcellus','Heterocephalus_glaber']]
assert list(s.gestation_days)==[68,70] and list(s.female_maturity_days)==[66,228]
navy,teal,rust='#18354b','#117669','#bb542a'

def style_scatter(ax, font, zh):
    ax.set_xscale('log'); ax.set_yscale('log')
    ax.scatter(d.gestation_days, d.maximum_longevity_yrs, s=10, c='#7693a2', alpha=.48, lw=0)
    ax.set_xlabel('孕期（天）' if zh else 'Gestation (days)', fontproperties=font)
    ax.set_ylabel('最大寿命（年）' if zh else 'Maximum lifespan (years)', fontproperties=font)
    ax.spines[['right', 'top']].set_visible(False)
    ax.tick_params(labelsize=9, colors=navy)

def finish_ticks(ax):
    for axis, ticks in [(ax.xaxis, [10, 20, 50, 100, 200, 500]), (ax.yaxis, [2, 5, 10, 20, 50, 100, 200])]:
        axis.set_ticks(ticks, labels=[str(v) for v in ticks])

for zh in [False, True]:
    font = zh_font(10) if zh else FontProperties(size=10)
    fig, ax = plt.subplots(figsize=(6.4, 3.4), layout='constrained')
    style_scatter(ax, font, zh)
    finish_ticks(ax)
    ax.set_title('644 种真兽类' if zh else '644 eutherian species', loc='left', fontproperties=font, color=navy)
    fig.savefig(root/'analysis/figures'/('gestation_zh.png' if zh else 'gestation_en.png'), dpi=210)
    plt.close(fig)

    fig, ax = plt.subplots(figsize=(6.4, 3.4), layout='constrained')
    style_scatter(ax, font, zh)
    labels = ['豚鼠', '裸鼹鼠'] if zh else ['Guinea pig', 'Naked mole-rat']
    shifts = [(30, -35), (-44, 37)]
    for row, name, color, shift in zip(s.itertuples(), labels, [rust, teal], shifts):
        xy = (row.gestation_days, row.maximum_longevity_yrs)
        ax.scatter(*xy, s=45, c=color, zorder=5, edgecolors='white')
        ax.annotate(name, xy, xytext=shift, textcoords='offset points', color=color, fontproperties=font,
                    arrowprops=dict(arrowstyle='-', color=color), bbox=dict(fc='white', ec='none', alpha=.9))
    finish_ticks(ax)
    ax.set_title('孕期相近的两个物种' if zh else 'Two species with similar gestations', loc='left', fontproperties=font, color=navy)
    fig.savefig(root/'analysis/figures'/('pair_zh.png' if zh else 'pair_en.png'), dpi=210)
    plt.close(fig)
```
