## Supplement for "Gestation and Longevity: A developmental model for predicting maximum lifespan in mammals": growth.py

```
"""Matched birth and weaning mass, plus event source sensitivity."""
import numpy as np
import pandas as pd
from scipy.stats import t
import rebuild_macro_pgls as m


def main():
    mapping, tree = m.read_nexus_trees(m.MCC_PATH)[0]
    index = m.index_tree_tips(mapping)
    raw = m.add_flags(m.load_anage(), set(index))
    df = m.subset_frame(raw,'main').sort_values('binomial_tree').reset_index(drop=True)
    names = df.binomial_tree.tolist()
    tips = {index[n]:n for n in names}
    assert len(tips)==len(df)==644
    tree = m.prune_to_tips(tree,set(tips))
    m.rename_tips(tree,tips)
    cov = m.phylogenetic_covariance(tree,names)
    df['M']=df.log10_adult_weight_g
    g,a=df.gestation_days,df.female_maturity_days
    df['D']=np.log10(g+a)
    df['R']=np.log10(g/a)
    df['F']=np.log10(g/(g+a))
    assert np.allclose(df.D,df.log10_time_to_maturity_days)
    df['G']=np.log10(g)
    df['A']=np.log10(a/365.25)
    df['T']=df.log10_max_longevity
    df['Y']=df.log10_adult_lifespan
    pan=pd.read_csv(m.DATA/'PanTHERIA_1-0_WR05_Aug2008.txt',sep='\t',encoding='latin1',na_values=[-999])
    pan.index=pan.MSW05_Binomial.str.replace(' ','_')
    assert pan.index.is_unique and len(pan)==5416
    df['days']=df.binomial_anage.map(pan['2-1_AgeatEyeOpening_d'])
    df['E']=np.log10(1+df.days)
    birth=pd.read_csv(m.ANAGE_PATH,sep='\t',dtype=str).set_index('HAGRID')
    for k,field in [('B','Birth weight (g)'),('L','Litter/Clutch size')]:
        df[k]=np.log10(pd.to_numeric(df.hagrid.map(birth[field]),errors='coerce'))
    for k,field in [('W','Weaning weight (g)'),('H','Weaning (days)'),('K','Growth rate (1/days)')]:
        x=pd.to_numeric(df.hagrid.map(birth[field]),errors='coerce')
        df[k]=np.log10(x.where(x>0))
    fits=[]
    def fit(z,group,y,model):
        X=m.design_matrix(z,list(model))
        r=m.pgls_fit(z[y].to_numpy(),X,cov[np.ix_(z.index,z.index)])
        for i,k in enumerate(model,1):
            b=r['beta'][i]
            h=t.ppf(.975,len(z)-X.shape[1])*r['se'][i]
            fits.append([group,len(z),y,model,k,b,b-h,b+h,r['aic']])
        return r['beta']
    eye=df.dropna(subset=['E']).copy()
    for scenario in ['raw','birth','exclude']:
        z=eye.copy()
        hit=z.binomial_anage=='Acomys_cahirinus'
        assert z.loc[hit,'days'].tolist()==[7.]
        if scenario=='birth': z.loc[hit,'E']=0
        if scenario=='exclude': z=z[~hit]
        fit(z,scenario,'E','MDF')
        fit(z,scenario,'Y','MDFE')
    pair=df.dropna(subset=list('BWHL')).copy()
    pair['C']=pair.W-pair.B
    pair[['binomial_anage','order','M','D','F','B','W','H','L','C','Y','T']].to_csv(m.OUT/'growth_species.csv',index=False)
    print(pair.order.value_counts(),pair[pair.C<=0].binomial_anage.tolist())
    for y in 'BWCYT':
        for model in ['MDFL','MDFLH'] if y in 'WC' else ['MDFL','MDFLBWH'] if y in 'YT' else ['MDFL']:
            fit(pair,'paired',y,model)
    fit(pair,'paired','W','MDFLHB')
    fit(df.dropna(subset=['K']),'growth','K','MDF')
    kset=df.dropna(subset=['K','L'])
    for spec in ['MDFL','MGAL']:
        fit(kset,'rate', 'K',spec)
    for y in 'BWC':
        fit(pair,'separate',y,'MGAL')
    cv=[]
    for order in kset.order.unique():
        train=kset[kset.order!=order]
        test=kset[kset.order==order]
        for model in ['MDL','MDFL']:
            b=fit(train,'omit_'+order,'K',model)
            cv.append([order,len(test),'K',model,(test.K-m.design_matrix(test,list(model))@b).abs().mean()])
    for order in pair.order.unique():
        train=pair[pair.order!=order]
        test=pair[pair.order==order]
        for y in 'BWCY':
            for model in (['MDL','MDFL'] if y!='Y' else ['MDFL','MDFLBWH']):
                b=fit(train,'omit_'+order,y,model)
                e=(test[y]-m.design_matrix(test,list(model))@b).abs()
                cv.append([order,len(test),y,model,e.mean()])
    out=pd.DataFrame(fits,columns='sample n y model term beta low high aic'.split())
    out.to_csv(m.OUT/'growth_fits.csv',index=False)
    print(out[~out['sample'].str.startswith('omit') & (out.term=='F')].round(3).to_string(index=False))
    c=pd.DataFrame(cv,columns='order n y model mae'.split())
    c.to_csv(m.OUT/'growth_cv.csv',index=False)
    print(c.assign(weighted=c.mae*c.n/c.groupby(['y','model']).n.transform('sum')).groupby(['y','model']).agg({'mae':'mean','weighted':'sum'}))


if __name__=='__main__':
    main()
```
