## Supplement for "Gestation and Longevity: A developmental model for predicting maximum lifespan in mammals": independent.py

```
"""External outcomes. Original species as sampling units, family-blocked CV."""
import numpy as np
import pandas as pd
from scipy.stats import t
import rebuild_macro_pgls as m


def main():
    mapping, raw_tree = m.read_nexus_trees(m.MCC_PATH)[0]
    index = m.index_tree_tips(mapping)
    raw = m.add_flags(m.load_anage(), set(index))
    df = m.subset_frame(raw,'main').sort_values('binomial_tree').reset_index(drop=True)
    names = df.binomial_tree.tolist()
    tips = {index[n]:n for n in names}
    assert len(tips)==len(df)==644
    def subtree_cov(sub_df):
        labs = sub_df.binomial_tree.tolist()
        sub_tips = {index[n]: n for n in labs}
        pruned = m.prune_to_tips(raw_tree, set(sub_tips))
        m.rename_tips(pruned, sub_tips)
        return m.phylogenetic_covariance(pruned, labs)
    df['M']=df.log10_adult_weight_g
    g,a=df.gestation_days,df.female_maturity_days
    df['D']=np.log10(g+a)
    df['R']=np.log10(g/a)
    df['F']=np.log10(g/(g+a))
    assert np.allclose(df.D,df.log10_time_to_maturity_days)
    df['G'],df['A']=np.log10(g),np.log10(a)
    df['L']=df.log10_max_longevity
    prior=set(pd.read_csv(m.OUT/'aging_species.csv').binomial_anage)
    wild=pd.read_excel(m.DATA/'pnas.1911999117.sd03.xlsx')
    wild=wild[wild.Species!='Homo_sapiens'].copy()
    wild['name']=wild.Species.str.split('_').str[:2].str.join('_')
    wild['matched']=wild.name.isin(df.binomial_anage)
    wild['prior']=wild.name.isin(prior)
    wild[['Species','Population','Type','name','matched','prior','b1_female_siler','b1_male_siler','b0_female_siler','b1_female_siler_SE']].to_csv(m.OUT/'wild_audit.csv',index=False)
    fits,cv,used=[],[],[]
    def analyze(label,series,models=('M','MG','MA','MD','MAG','MDF')):
        sub=df.copy()
        sub['y']=sub.binomial_anage.map(series)
        sub=sub.dropna(subset=['y'])
        assert np.isfinite(sub.y).all() and len(sub)>6
        used.append(sub[['binomial_anage','order','family','M','G','A','D','F','L','y']].assign(endpoint=label))
        for family in [None,*sub.family.unique()]:
            tr=sub[sub.family!=family]
            te=sub[sub.family==family]
            for spec in models:
                X=m.design_matrix(tr,list(spec))
                fit=m.pgls_fit(tr.y.to_numpy(),X,subtree_cov(tr))
                for j,k in enumerate(spec,1):
                    h=t.ppf(.975,len(tr)-X.shape[1])*fit['se'][j]
                    b=fit['beta'][j]
                    fits.append([label,family or 'none',len(tr),spec,k,b,b-h,b+h,fit['lambda']])
                for n,e in zip(te.binomial_anage,te.y-m.design_matrix(te,list(spec))@fit['beta']):
                    cv.append([label,family,n,spec,e,abs(e)])
    fresh=wild[~wild.prior]
    for label,z,sex in [('wild',fresh,'female'),('male',fresh,'male'),('long',fresh[fresh.Type=='longitudinal'],'female'),
                        ('no_rodents',fresh[~fresh.name.isin(df[df.order=='Rodentia'].binomial_anage)],'female'),
                        ('exact',fresh[fresh.name==fresh.Species],'female'),('all_wild',wild,'female'),
                        ('precision',fresh[fresh.b1_female_siler_SE/fresh.b1_female_siler<.5],'female')]:
        b=z['b1_'+sex+'_siler']
        assert (b.dropna()>0).all()
        analyze(label,np.log10(np.log(2)/b).groupby(z.name).mean())
    analyze('intercept',fresh.groupby('name').b0_female_siler.mean())
    analyze('wild_median',np.log10(fresh.longevity_50_female).groupby(fresh.name).mean())
    mut=pd.read_excel(m.DATA/'m7.xlsx')
    rates=mut.groupby(['Species','Individual'])['Substitution rate per year'].median().groupby(level=0).median()
    mapping=dict(zip(['Black-and-white colobus','Giraffe','Horse','Human','Lion','Mouse','Naked mole-rat','Rabbit','Rat','Ring-tailed lemur','Tiger','Dog','Ferret'],
                     'Colobus_guereza Giraffa_camelopardalis Equus_caballus Homo_sapiens Panthera_leo Mus_musculus Heterocephalus_glaber Oryctolagus_cuniculus Rattus_norvegicus Lemur_catta Panthera_tigris Canis_lupus Mustela_putorius'.split()))
    rates=rates.rename(index=mapping)
    specs=['M','MG','MA','MD','MAG','ML','MLD']
    analyze('mutation',np.log10(rates.drop(['Canis_lupus','Mustela_putorius','Equus_caballus'])),specs)
    analyze('mutation_broad',np.log10(rates),specs)
    prot=pd.read_excel(m.DATA/'p5.xlsx',sheet_name=None)
    rates={}
    for sheet,name in zip(['Mouse','Rat','Guinea pig','Naked mole rat','Humpback whale','Human','Bowhead whale rep 1','Bowhead whale rep 2'],
                          'Mus_musculus Rattus_norvegicus Cavia_porcellus Heterocephalus_glaber Megaptera_novaeangliae Homo_sapiens Balaena_mysticetus Balaena_mysticetus'.split()):
        tab=prot[sheet].iloc[:,:2].copy()
        tab.columns=['gene','rate']
        tab.rate=pd.to_numeric(tab.rate,errors='coerce')
        rates[sheet]=tab[tab.rate>0].groupby('gene').rate.median().rename(name)
    wide=pd.concat(list(rates.values()),axis=1)
    rates10={}
    for sheet,name in [('Mouse','Mus_musculus'),('Rat','Rattus_norvegicus'),('Hamster','Mesocricetus_auratus'),
                       ('Guinea pig','Cavia_porcellus'),('Chinchilla','Chinchilla_lanigera'),('Beaver','Castor_canadensis'),
                       ('Naked mole rat','Heterocephalus_glaber'),('Humpback whale','Megaptera_novaeangliae'),
                       ('Human','Homo_sapiens'),('Bowhead whale rep 1','Balaena_mysticetus'),('Bowhead whale rep 2','Balaena_mysticetus')]:
        tab=prot[sheet].iloc[:,:2].copy()
        tab.columns=['gene','rate']
        tab.rate=pd.to_numeric(tab.rate,errors='coerce')
        rates10[sheet]=tab[tab.rate>0].groupby('gene').rate.median().rename(name)
    wide10=pd.concat(list(rates10.values()),axis=1)
    for k,z in [('protein_10',wide10.dropna()),('protein_10_all',wide10)]:
        analyze(k,np.log10(z.median().groupby(level=0).mean()),['M','MG','MA','MD','ML'])
    for k,z in [('protein',wide.dropna()),('protein_all',wide)]:
        analyze(k,np.log10(z.median().groupby(level=0).mean()),['M','MG','MA','MD','ML'])
    u=pd.concat(used)
    u.to_csv(m.OUT/'external_species.csv',index=False)
    f=pd.DataFrame(fits,columns='endpoint omitted n model term beta lo hi lambda'.split())
    f.to_csv(m.OUT/'external_fits.csv',index=False)
    c=pd.DataFrame(cv,columns='endpoint family species model error mae'.split())
    assert not c.duplicated(['endpoint','species','model']).any() and np.isfinite(c.mae).all()
    c.to_csv(m.OUT/'external_cv.csv',index=False)
    keys=['endpoint','model']
    summary=pd.concat([c.groupby(keys).mae.mean(),c.groupby(keys+['family']).mae.mean().groupby(level=keys).mean()],axis=1)
    summary.columns=['species','family']
    summary.to_csv(m.OUT/'external_mae.csv')
    print(f.query("omitted=='none' and model=='MD' and term=='D'").round(3).to_string(index=False))
    print(summary.family.unstack().round(3).to_string())


if __name__=='__main__':
    main()
```
