## Supplement for "Gestation and Longevity: A developmental model for predicting maximum lifespan in mammals": paired_endpoints.py

```
"""Directly compare slopes on matched female populations. Run after independent.py."""
import numpy as np
import pandas as pd
from scipy.stats import t
import rebuild_macro_pgls as m
import matplotlib
matplotlib.use('Agg')
import matplotlib.pyplot as plt

df=pd.read_csv(m.OUT/'external_species.csv').query("endpoint=='wild'").reset_index(drop=True)
w=pd.read_excel(m.DATA/'pnas.1911999117.sd03.xlsx')
w['name']=w.Species.str.split('_').str[:2].str.join('_')
w=w[w.name.isin(df.binomial_anage)&w.b1_female_siler.gt(0)&w.longevity_50_female.gt(0)].copy()
w['H']=np.log10(np.log(2)/w.b1_female_siler)
w['S']=np.log10(w.longevity_50_female)
v=w.groupby('name')[['H','S']].mean()
df=df.join(v,on='binomial_anage')
assert len(df)==46 and np.allclose(df.y,df.H)
df['gap']=df.S-df.H
df.to_csv(m.OUT/'paired_species.csv',index=False)
print(len(w),df.family.nunique(),df.D.corr(df.F))
tree=m.read_nexus_trees(m.MCC_PATH)[0]
ix=m.index_tree_tips(tree[0])
names=df.binomial_anage.tolist()
tips={ix[n]:n for n in names}
p=m.prune_to_tips(tree[1],set(tips))
m.rename_tips(p,tips)
V=m.phylogenetic_covariance(p,names)
rows=[]
for y in ['S','H','gap']:
 for model in ['MD','MDF','MA','MAG']:
    for omit in ['none',*df.family.unique()]:
        mask=(df.family!=omit).to_numpy()
        X=m.design_matrix(df[mask],list(model))
        fit=m.pgls_fit(df.loc[mask,y].to_numpy(),X,V[np.ix_(mask,mask)])
        for j,k in enumerate(model,1):
            b=fit['beta'][j]
            h=t.ppf(.975,len(X)-X.shape[1])*fit['se'][j]
            rows.append([y,model,omit,k,b,b-h,b+h,fit['lambda']])
r=pd.DataFrame(rows,columns='y model omit term beta lo hi lam'.split())
r.to_csv(m.OUT/'paired_fits.csv',index=False)
print(r.query("omit=='none' and term!='M'").round(4).to_string(index=False))
print(r.query("term=='F'").groupby('y').beta.agg(['min','max']))
fig,ax=plt.subplots(1,2,figsize=(9.2,3.45),layout='constrained')
for a,k,title,color in zip(ax,['D','F'],['A   Developmental duration','B   Prenatal fraction'],['#11675f','#aa4d26']):
    z=r.query("model=='MDF' and omit=='none' and term==@k")
    a.axvline(0,color='#737e86',lw=1,ls=':')
    for i,row in enumerate(z.itertuples()):
        a.errorbar(row.beta,2-i,xerr=row.hi-row.beta,fmt='o',color=color,capsize=4,lw=2)
    a.set_yticks([2,1,0],['Median age','Doubling time','Log ratio'])
    a.set_ylim(-.6,2.6)
    a.set_title(title,loc='left',fontsize=12)
    a.set_xlabel('Log–log slope (95% CI)')
    a.spines[['right','top','left']].set_visible(False)
    a.grid(axis='y',alpha=.18)
fig.savefig(m.ROOT/'analysis/figures/paired_endpoints.png',dpi=230)
from pathlib import Path
import sys
sys.path.insert(0, str(m.ROOT/'analysis'))
from zh_font import zh_font
cn=zh_font(11)
for a,title in zip(ax,['A   发育总时长','B   出生前占比']):
    a.set_title(title,loc='left',fontproperties=cn)
    a.set_yticks([2,1,0],['中位死亡年龄','倍增时间','二者比值'],fontproperties=cn)
    a.set_xlabel('对数斜率（95% 区间）',fontproperties=cn)
fig.savefig(m.ROOT/'analysis/figures/paired_endpoints_zh.png',dpi=230)
```
