## Supplement for "Gestation and Longevity: A developmental model for predicting maximum lifespan in mammals": rebuild_from_data.py

```
"""Rebuild the manuscript tables and figures from the frozen data files."""
from pathlib import Path
import subprocess
import sys

ROOT = Path(__file__).resolve().parents[1]
STEPS = [
    "rebuild_macro_pgls",
    "gestation",
    "development",
    "duration_checks",
    "eye",
    "growth",
    "aging",
    "independent",
    "replication",
    "external_robustness",
    "paired_endpoints",
    "gestation_figure",
    "timeline_figure",
    "figure5_errors",
    "figure6_forest",
]


def main():
    (ROOT / "analysis" / "figures").mkdir(parents=True, exist_ok=True)
    (ROOT / "analysis" / "output").mkdir(parents=True, exist_ok=True)
    for step in STEPS:
        script = ROOT / "analysis" / f"{step}.py"
        print("RUN", step, flush=True)
        subprocess.run([sys.executable, str(script)], cwd=ROOT / "analysis", check=True)


if __name__ == "__main__":
    main()
```
