## Supplement for "Gestation and Longevity: A developmental model for predicting maximum lifespan in mammals": rebuild_macro_pgls.py

```
#!/usr/bin/env python3
"""Rebuild the mammalian macro life-history table and run OLS/PGLS.

This script does not recover the lost ChatGPT sandbox files. It rebuilds a
new, auditable analysis from AnAge Build 15 and Upham et al. 2019 DNA-only
trees, using the inclusion rules specified in 04_修订版理论文稿.md.
"""

from __future__ import annotations

import csv
import json
import math
import re
from collections import Counter, defaultdict
from dataclasses import dataclass, field
from pathlib import Path

import numpy as np
import pandas as pd
from scipy import stats
from scipy.optimize import minimize_scalar

ROOT = Path(__file__).resolve().parents[1]
DATA = ROOT / "data"
OUT = ROOT / "analysis" / "output"
OUT.mkdir(parents=True, exist_ok=True)

ANAGE_PATH = DATA / "anage_data.txt"
MCC_PATH = DATA / "MamPhy_DNAonly_NDexp_MCC.tre"
SAMPLE100_PATH = DATA / "MamPhy_DNAonly_NDexp_sample100.trees"

NON_EUTHERIAN_ORDERS = {
    "Monotremata",
    "Didelphimorphia",
    "Paucituberculata",
    "Microbiotheria",
    "Dasyuromorphia",
    "Peramelemorphia",
    "Notoryctemorphia",
    "Diprotodontia",
}

# AnAge Build 15 still lists the snow leopard as Uncia uncia.
TREE_SYNONYMS = {
    "Uncia_uncia": "Panthera_uncia",
}

CONVERSATION_SPECIES = [
    ("Felis", "catus"),
    ("Felis", "nigripes"),
    ("Panthera", "pardus"),
    ("Uncia", "uncia"),
    ("Panthera", "leo"),
    ("Panthera", "tigris"),
    ("Acinonyx", "jubatus"),
    ("Neofelis", "nebulosa"),
    ("Leptailurus", "serval"),
    ("Homo", "sapiens"),
    ("Pan", "troglodytes"),
    ("Pan", "paniscus"),
    ("Gorilla", "gorilla"),
    ("Hylobates", "lar"),
    ("Macaca", "mulatta"),
    ("Macaca", "fuscata"),
    ("Macaca", "fascicularis"),
    ("Papio", "anubis"),
    ("Pongo", "pygmaeus"),
    ("Saimiri", "sciureus"),
    ("Callithrix", "jacchus"),
    ("Sapajus", "apella"),
    ("Cebus", "capucinus"),
    ("Rhinopithecus", "roxellana"),
    ("Mus", "musculus"),
    ("Rattus", "norvegicus"),
    ("Heterocephalus", "glaber"),
    ("Cavia", "porcellus"),
    ("Myotis", "lucifugus"),
    ("Myotis", "brandtii"),
    ("Eptesicus", "fuscus"),
    ("Balaena", "mysticetus"),
    ("Tursiops", "truncatus"),
    ("Balaenoptera", "musculus"),
    ("Balaenoptera", "acutorostrata"),
    ("Phocoena", "phocoena"),
    ("Loxodonta", "africana"),
]


def to_float(value):
    if value is None:
        return None
    text = str(value).strip()
    if text == "":
        return None
    try:
        return float(text)
    except ValueError:
        return None


def log10_or_nan(value):
    if value is None or not np.isfinite(value) or value <= 0:
        return np.nan
    return math.log10(value)


# ---------------------------------------------------------------------------
# Tree parsing
# ---------------------------------------------------------------------------

@dataclass
class Node:
    name: str | None = None
    length: float = 0.0
    children: list = field(default_factory=list)


def strip_nexus_comments(text: str) -> str:
    return re.sub(r"\[[^\]]*\]", "", text)


def parse_translate(block: str) -> dict[str, str]:
    mapping = {}
    for raw in block.split(","):
        item = raw.strip().rstrip(";").strip()
        if not item:
            continue
        parts = item.split()
        if len(parts) >= 2:
            mapping[parts[0]] = parts[1]
    return mapping


def parse_newick(text: str) -> Node:
    s = text.strip()
    if s.endswith(";"):
        s = s[:-1]
    i = 0
    n = len(s)

    def parse_node() -> Node:
        nonlocal i
        node = Node()
        if i < n and s[i] == "(":
            i += 1
            while True:
                node.children.append(parse_node())
                if i >= n:
                    raise ValueError("Unbalanced Newick")
                if s[i] == ",":
                    i += 1
                    continue
                if s[i] == ")":
                    i += 1
                    break
                raise ValueError(f"Unexpected character {s[i]!r} at {i}")
        start = i
        while i < n and s[i] not in ",():":
            i += 1
        name = s[start:i].strip()
        if name:
            node.name = name
        if i < n and s[i] == ":":
            i += 1
            start = i
            while i < n and s[i] not in ",()":
                i += 1
            node.length = float(s[start:i])
        return node

    tree = parse_node()
    if i != n:
        raise ValueError(f"Trailing Newick content at {i}: {s[i:i+40]!r}")
    return tree


def read_nexus_trees(path: Path) -> list[tuple[dict[str, str], Node]]:
    raw = path.read_text(encoding="utf-8", errors="replace")
    cleaned = strip_nexus_comments(raw)
    translate_match = re.search(
        r"TRANSLATE\s+(.*?);", cleaned, flags=re.IGNORECASE | re.DOTALL
    )
    if not translate_match:
        raise ValueError(f"No TRANSLATE block in {path}")
    mapping = parse_translate(translate_match.group(1))
    trees = []
    for match in re.finditer(
        r"TREE\s+[^=]+=\s*(\S.*?);", cleaned, flags=re.IGNORECASE | re.DOTALL
    ):
        trees.append((mapping, parse_newick(match.group(1))))
    if not trees:
        raise ValueError(f"No TREE statements in {path}")
    return trees


def tip_binomial(taxlabel: str) -> str | None:
    label = taxlabel.strip()
    if label.startswith("_"):
        return None
    parts = label.split("_")
    if len(parts) < 2:
        return None
    genus, species = parts[0], parts[1]
    if not genus or not species:
        return None
    return f"{genus}_{species}"


def index_tree_tips(mapping: dict[str, str]) -> dict[str, str]:
    """Map binomial -> translate id."""
    out = {}
    duplicates = []
    for tip_id, taxlabel in mapping.items():
        binomial = tip_binomial(taxlabel)
        if binomial is None:
            continue
        if binomial in out:
            duplicates.append(binomial)
            continue
        out[binomial] = tip_id
    return out


def prune_to_tips(node: Node, keep_ids: set[str]) -> Node | None:
    if not node.children:
        if node.name in keep_ids:
            return Node(name=node.name, length=node.length, children=[])
        return None
    kept = []
    for child in node.children:
        pruned = prune_to_tips(child, keep_ids)
        if pruned is not None:
            kept.append(pruned)
    if not kept:
        return None
    if len(kept) == 1:
        kept[0].length += node.length
        return kept[0]
    return Node(name=node.name, length=node.length, children=kept)


def rename_tips(node: Node, id_to_binomial: dict[str, str]) -> None:
    if not node.children:
        node.name = id_to_binomial[node.name]
        return
    for child in node.children:
        rename_tips(child, id_to_binomial)


def collect_tips(node: Node) -> list[str]:
    if not node.children:
        return [node.name]
    names = []
    for child in node.children:
        names.extend(collect_tips(child))
    return names


def phylogenetic_covariance(tree: Node, tip_order: list[str]) -> np.ndarray:
    index = {name: i for i, name in enumerate(tip_order)}
    n = len(tip_order)
    cov = np.zeros((n, n), dtype=float)

    def walk(node: Node, dist_from_root: float):
        here = dist_from_root + (node.length if node is not tree else 0.0)
        if not node.children:
            i = index[node.name]
            cov[i, i] = here
            return [i]
        descendant_groups = []
        for child in node.children:
            descendant_groups.append(walk(child, here))
        all_desc = []
        for i, group_i in enumerate(descendant_groups):
            all_desc.extend(group_i)
            for group_j in descendant_groups[i + 1 :]:
                for a in group_i:
                    for b in group_j:
                        cov[a, b] = here
                        cov[b, a] = here
        return all_desc

    walk(tree, 0.0)
    # Numerical guard: ensure strictly positive diagonals.
    diag = np.diag(cov).copy()
    if np.any(diag <= 0):
        raise ValueError("Non-positive root-to-tip distance in covariance matrix")
    return cov


def apply_pagel_lambda(cov: np.ndarray, lam: float) -> np.ndarray:
    out = cov.copy()
    off = ~np.eye(out.shape[0], dtype=bool)
    out[off] *= lam
    # Keep a tiny ridge for lambda near 0/1 and nearly singular trees.
    ridge = 1e-10 * np.mean(np.diag(out))
    np.fill_diagonal(out, np.diag(out) + ridge)
    return out


# ---------------------------------------------------------------------------
# Models
# ---------------------------------------------------------------------------

def design_matrix(df: pd.DataFrame, predictors: list[str]) -> np.ndarray:
    cols = [np.ones(len(df))]
    for name in predictors:
        cols.append(df[name].to_numpy(dtype=float))
    return np.column_stack(cols)


def ols_fit(y: np.ndarray, X: np.ndarray) -> dict:
    n, k = X.shape
    beta, *_ = np.linalg.lstsq(X, y, rcond=None)
    fitted = X @ beta
    resid = y - fitted
    dof = n - k
    sse = float(resid @ resid)
    sst = float(((y - y.mean()) ** 2).sum())
    sigma2 = sse / dof
    xtx_inv = np.linalg.inv(X.T @ X)
    se = np.sqrt(np.diag(xtx_inv) * sigma2)
    tstat = beta / se
    pval = 2 * stats.t.sf(np.abs(tstat), dof)
    r2 = 1.0 - sse / sst if sst > 0 else np.nan
    adj_r2 = 1.0 - (1.0 - r2) * (n - 1) / dof if dof > 0 else np.nan
    ll = -0.5 * n * (math.log(2 * math.pi) + math.log(sse / n) + 1.0)
    aic = -2 * ll + 2 * (k + 1)
    return {
        "n": int(n),
        "k": int(k),
        "beta": beta,
        "se": se,
        "t": tstat,
        "p": pval,
        "r2": r2,
        "adj_r2": adj_r2,
        "aic": aic,
        "ll": ll,
        "sigma2": sigma2,
        "resid": resid,
        "fitted": fitted,
        "lambda": None,
    }


def gls_loglik(y: np.ndarray, X: np.ndarray, cov: np.ndarray, lam: float) -> tuple[float, dict]:
    V = apply_pagel_lambda(cov, lam)
    # Solve V = L L.T
    try:
        L = np.linalg.cholesky(V)
    except np.linalg.LinAlgError:
        return -np.inf, {}
    # Whitened system
    yw = np.linalg.solve(L, y)
    Xw = np.linalg.solve(L, X)
    beta, *_ = np.linalg.lstsq(Xw, yw, rcond=None)
    resid_w = yw - Xw @ beta
    n, k = X.shape
    sse = float(resid_w @ resid_w)
    if sse <= 0:
        return -np.inf, {}
    sigma2 = sse / n  # ML
    logdet = 2.0 * np.log(np.diag(L)).sum()
    ll = -0.5 * (n * math.log(2 * math.pi) + logdet + n * math.log(sigma2) + n)
    # SE from GLS covariance, using ML sigma2 scaled to REML-like n-k for inference
    xt_vinv_x = Xw.T @ Xw
    try:
        cov_beta = np.linalg.inv(xt_vinv_x) * (sse / (n - k))
    except np.linalg.LinAlgError:
        return -np.inf, {}
    se = np.sqrt(np.diag(cov_beta))
    fitted = X @ beta
    resid = y - fitted
    return ll, {
        "n": int(n),
        "k": int(k),
        "beta": beta,
        "se": se,
        "sigma2_ml": sigma2,
        "ll": ll,
        "resid": resid,
        "fitted": fitted,
        "lambda": lam,
        "sse_whitened": sse,
    }


def pgls_fit(y: np.ndarray, X: np.ndarray, cov: np.ndarray) -> dict:
    def objective(lam):
        ll, _ = gls_loglik(y, X, cov, float(lam))
        return -ll

    opt = minimize_scalar(objective, bounds=(0.0, 1.0), method="bounded", options={"xatol": 1e-4})
    lam = float(opt.x)
    ll, packed = gls_loglik(y, X, cov, lam)
    if not packed:
        raise RuntimeError("PGLS failed")
    n, k = X.shape
    dof = n - k
    tstat = packed["beta"] / packed["se"]
    pval = 2 * stats.t.sf(np.abs(tstat), dof)
    aic = -2 * ll + 2 * (k + 2)  # coefficients + sigma + lambda
    packed.update(
        {
            "t": tstat,
            "p": pval,
            "aic": aic,
            "ll": ll,
            "r2": np.nan,
            "adj_r2": np.nan,
        }
    )
    return packed


def vif_values(df: pd.DataFrame, predictors: list[str]) -> dict[str, float]:
    out = {}
    for i, target in enumerate(predictors):
        others = [p for p in predictors if p != target]
        y = df[target].to_numpy(dtype=float)
        X = design_matrix(df, others)
        fit = ols_fit(y, X)
        r2 = fit["r2"]
        out[target] = float(1.0 / (1.0 - r2)) if r2 < 1 else np.inf
    return out


def pack_fit(fit: dict, names: list[str]) -> dict:
    coefs = []
    for i, name in enumerate(names):
        coefs.append(
            {
                "term": name,
                "estimate": float(fit["beta"][i]),
                "se": float(fit["se"][i]),
                "t": float(fit["t"][i]),
                "p": float(fit["p"][i]),
            }
        )
    return {
        "n": fit["n"],
        "aic": float(fit["aic"]),
        "ll": float(fit["ll"]),
        "r2": None if fit["r2"] is None or (isinstance(fit["r2"], float) and math.isnan(fit["r2"])) else float(fit["r2"]),
        "adj_r2": None
        if fit.get("adj_r2") is None
        or (isinstance(fit.get("adj_r2"), float) and math.isnan(fit.get("adj_r2")))
        else float(fit["adj_r2"]),
        "lambda": None if fit["lambda"] is None else float(fit["lambda"]),
        "coefficients": coefs,
    }


# ---------------------------------------------------------------------------
# Data construction
# ---------------------------------------------------------------------------

def load_anage() -> pd.DataFrame:
    rows = []
    with ANAGE_PATH.open(encoding="utf-8", errors="replace") as handle:
        reader = csv.DictReader(handle, delimiter="\t")
        for raw in reader:
            genus = raw["Genus"].strip()
            species = raw["Species"].strip()
            binomial_anage = f"{genus}_{species}"
            binomial_tree = TREE_SYNONYMS.get(binomial_anage, binomial_anage)
            longevity = to_float(raw["Maximum longevity (yrs)"])
            fmat_days = to_float(raw["Female maturity (days)"])
            gestation = to_float(raw["Gestation/Incubation (days)"])
            weight = to_float(raw["Adult weight (g)"])
            fmat_years = None if fmat_days is None else fmat_days / 365.25
            adult_lifespan = None
            if longevity is not None and fmat_years is not None:
                adult_lifespan = longevity - fmat_years
            ttm_days = None
            if gestation is not None and fmat_days is not None:
                ttm_days = gestation + fmat_days
            rows.append(
                {
                    "hagrid": raw["HAGRID"].strip(),
                    "class": raw["Class"].strip(),
                    "order": raw["Order"].strip(),
                    "family": raw["Family"].strip(),
                    "genus": genus,
                    "species": species,
                    "binomial_anage": binomial_anage,
                    "binomial_tree": binomial_tree,
                    "common_name": raw["Common name"].strip(),
                    "female_maturity_days": fmat_days,
                    "female_maturity_years": fmat_years,
                    "gestation_days": gestation,
                    "adult_weight_g": weight,
                    "maximum_longevity_yrs": longevity,
                    "adult_lifespan_yrs": adult_lifespan,
                    "time_to_maturity_days": ttm_days,
                    "specimen_origin": raw["Specimen origin"].strip(),
                    "sample_size": raw["Sample size"].strip(),
                    "data_quality": raw["Data quality"].strip(),
                    "source": raw["Source"].strip(),
                }
            )
    return pd.DataFrame(rows)


def add_flags(df: pd.DataFrame, tree_binomials: set[str]) -> pd.DataFrame:
    out = df.copy()
    out["is_mammal"] = out["class"].eq("Mammalia")
    out["is_eutherian"] = out["is_mammal"] & ~out["order"].isin(NON_EUTHERIAN_ORDERS)
    required = [
        "female_maturity_days",
        "gestation_days",
        "adult_weight_g",
        "maximum_longevity_yrs",
        "adult_lifespan_yrs",
    ]
    complete = pd.Series(True, index=out.index)
    for col in required:
        complete &= out[col].notna() & (out[col] > 0)
    out["complete_macro_fields"] = complete
    out["quality_main"] = out["data_quality"].isin(["acceptable", "high"])
    out["on_dna_tree"] = out["binomial_tree"].isin(tree_binomials)
    out["in_main_ols"] = out["is_eutherian"] & out["complete_macro_fields"] & out["quality_main"]
    out["in_main_pgls"] = out["in_main_ols"] & out["on_dna_tree"]
    out["in_quality_sensitivity"] = (
        out["is_eutherian"]
        & out["complete_macro_fields"]
        & out["data_quality"].isin(["acceptable", "high", "questionable"])
    )
    conv = {(g, s) for g, s in CONVERSATION_SPECIES}
    out["conversation_species"] = [
        (g, s) in conv for g, s in zip(out["genus"], out["species"])
    ]
    for col, src in [
        ("log10_adult_lifespan", "adult_lifespan_yrs"),
        ("log10_max_longevity", "maximum_longevity_yrs"),
        ("log10_gestation", "gestation_days"),
        ("log10_female_maturity_years", "female_maturity_years"),
        ("log10_adult_weight_g", "adult_weight_g"),
        ("log10_time_to_maturity_days", "time_to_maturity_days"),
    ]:
        out[col] = out[src].map(log10_or_nan)
    return out


MODELS = {
    "M1_mass": ["log10_adult_weight_g"],
    "M2_gestation_mass": ["log10_gestation", "log10_adult_weight_g"],
    "M3_maturity_mass": ["log10_female_maturity_years", "log10_adult_weight_g"],
    "M4_gestation_maturity_mass": [
        "log10_gestation",
        "log10_female_maturity_years",
        "log10_adult_weight_g",
    ],
    "M5_time_to_maturity_mass": ["log10_time_to_maturity_days", "log10_adult_weight_g"],
}


def subset_frame(df: pd.DataFrame, name: str) -> pd.DataFrame:
    if name == "main":
        return df[df["in_main_pgls"]].copy()
    if name == "main_ols_including_offtree":
        return df[df["in_main_ols"]].copy()
    if name == "exclude_human":
        return df[df["in_main_pgls"] & ~df["binomial_anage"].eq("Homo_sapiens")].copy()
    if name == "exclude_chiroptera":
        return df[df["in_main_pgls"] & ~df["order"].eq("Chiroptera")].copy()
    if name == "exclude_naked_mole_rat":
        return df[df["in_main_pgls"] & ~df["binomial_anage"].eq("Heterocephalus_glaber")].copy()
    if name == "exclude_cetacea":
        return df[df["in_main_pgls"] & ~df["order"].eq("Cetacea")].copy()
    if name == "exclude_human_bats_nmr_cetacea":
        return df[
            df["in_main_pgls"]
            & ~df["binomial_anage"].eq("Homo_sapiens")
            & ~df["order"].eq("Chiroptera")
            & ~df["binomial_anage"].eq("Heterocephalus_glaber")
            & ~df["order"].eq("Cetacea")
        ].copy()
    if name == "felidae":
        return df[df["in_main_pgls"] & df["family"].eq("Felidae")].copy()
    if name == "primates":
        return df[df["in_main_pgls"] & df["order"].eq("Primates")].copy()
    if name == "captivity_only":
        return df[df["in_main_pgls"] & df["specimen_origin"].eq("captivity")].copy()
    if name == "quality_plus_questionable":
        return df[df["in_quality_sensitivity"] & df["on_dna_tree"]].copy()
    if name == "conversation_complete":
        return df[
            df["conversation_species"]
            & df["complete_macro_fields"]
            & df["on_dna_tree"]
        ].copy()
    raise KeyError(name)


def fit_models(sample: pd.DataFrame, y_col: str, cov: np.ndarray | None, method: str) -> dict:
    y = sample[y_col].to_numpy(dtype=float)
    results = {}
    for model_name, predictors in MODELS.items():
        X = design_matrix(sample, predictors)
        names = ["intercept"] + predictors
        if method == "ols":
            fit = ols_fit(y, X)
        elif method == "pgls":
            fit = pgls_fit(y, X, cov)
        else:
            raise ValueError(method)
        packed = pack_fit(fit, names)
        packed["predictors"] = predictors
        packed["response"] = y_col
        packed["method"] = method
        results[model_name] = packed
        results[model_name]["_fit"] = fit
    return results


def residual_table(sample: pd.DataFrame, fit: dict, y_col: str) -> pd.DataFrame:
    resid = fit["resid"]
    sd = resid.std(ddof=1)
    out = sample[
        [
            "binomial_anage",
            "binomial_tree",
            "common_name",
            "order",
            "family",
            "adult_lifespan_yrs",
            "maximum_longevity_yrs",
            "gestation_days",
            "female_maturity_years",
            "adult_weight_g",
            "data_quality",
            "specimen_origin",
        ]
    ].copy()
    out["response"] = y_col
    out["fitted_log10"] = fit["fitted"]
    out["residual_log10"] = resid
    out["std_residual"] = resid / sd if sd > 0 else np.nan
    return out.sort_values("std_residual")


def summarize_multitree(values: list[float]) -> dict | None:
    arr = np.asarray(values, dtype=float)
    if arr.size == 0:
        return None
    return {
        "n_trees": int(arr.size),
        "mean": float(arr.mean()),
        "sd": float(arr.std(ddof=1)) if arr.size > 1 else 0.0,
        "min": float(arr.min()),
        "max": float(arr.max()),
        "q025": float(np.quantile(arr, 0.025)),
        "q975": float(np.quantile(arr, 0.975)),
    }


def json_ready(obj):
    if isinstance(obj, dict):
        return {k: json_ready(v) for k, v in obj.items() if k != "_fit"}
    if isinstance(obj, list):
        return [json_ready(v) for v in obj]
    if isinstance(obj, (np.floating,)):
        return float(obj)
    if isinstance(obj, (np.integer,)):
        return int(obj)
    return obj


def main():
    print("Loading AnAge...")
    anage = load_anage()

    print("Parsing MCC tree...")
    mcc_maps_trees = read_nexus_trees(MCC_PATH)
    mcc_mapping, mcc_tree = mcc_maps_trees[0]
    tree_index = index_tree_tips(mcc_mapping)
    flagged = add_flags(anage, set(tree_index))

    mammals = flagged[flagged["is_mammal"]].copy()
    mammals.to_csv(ROOT / "07_AnAge哺乳动物主表.csv", index=False)

    main_ols = flagged[flagged["in_main_ols"]].copy()
    main_pgls = flagged[flagged["in_main_pgls"]].copy()
    main_pgls.to_csv(ROOT / "07_主分析样本.csv", index=False)

    conversation = flagged[flagged["conversation_species"]].copy()
    conversation.to_csv(ROOT / "07_对话物种AnAge对照.csv", index=False)

    sample_counts = {
        "anage_rows": int(len(flagged)),
        "mammals": int(flagged["is_mammal"].sum()),
        "eutherians": int(flagged["is_eutherian"].sum()),
        "eutherian_complete": int((flagged["is_eutherian"] & flagged["complete_macro_fields"]).sum()),
        "main_ols": int(flagged["in_main_ols"].sum()),
        "main_pgls": int(flagged["in_main_pgls"].sum()),
        "main_ols_missing_from_tree": int((flagged["in_main_ols"] & ~flagged["on_dna_tree"]).sum()),
        "felidae_main_pgls": int((flagged["in_main_pgls"] & flagged["family"].eq("Felidae")).sum()),
        "primates_main_pgls": int((flagged["in_main_pgls"] & flagged["order"].eq("Primates")).sum()),
        "chiroptera_main_pgls": int((flagged["in_main_pgls"] & flagged["order"].eq("Chiroptera")).sum()),
        "cetacea_main_pgls": int((flagged["in_main_pgls"] & flagged["order"].eq("Cetacea")).sum()),
        "conversation_rows_found": int(flagged["conversation_species"].sum()),
        "conversation_complete_on_tree": int(
            (flagged["conversation_species"] & flagged["complete_macro_fields"] & flagged["on_dna_tree"]).sum()
        ),
        "quality_counts_main_pgls": dict(Counter(main_pgls["data_quality"])),
        "origin_counts_main_pgls": dict(Counter(main_pgls["specimen_origin"])),
        "order_counts_main_pgls": dict(Counter(main_pgls["order"])),
    }
    print(json.dumps(sample_counts, indent=2, ensure_ascii=False))

    unmatched = flagged[flagged["in_main_ols"] & ~flagged["on_dna_tree"]][
        ["binomial_anage", "binomial_tree", "order", "family", "data_quality"]
    ]
    unmatched.to_csv(OUT / "main_ols_unmatched_to_tree.csv", index=False)

    # Covariance for main PGLS sample on MCC tree
    def covariance_for(sample: pd.DataFrame, mapping: dict[str, str], tree: Node) -> tuple[pd.DataFrame, np.ndarray]:
        ordered = sample.sort_values("binomial_tree").reset_index(drop=True)
        keep_ids = set()
        id_to_binomial = {}
        missing = []
        for binomial in ordered["binomial_tree"]:
            tip_id = tree_index.get(binomial) if mapping is mcc_mapping else None
            # For sample trees, rebuild index from that mapping.
            if mapping is not mcc_mapping:
                local_index = index_tree_tips(mapping)
                tip_id = local_index.get(binomial)
            else:
                tip_id = tree_index.get(binomial)
            if tip_id is None:
                missing.append(binomial)
                continue
            keep_ids.add(tip_id)
            id_to_binomial[tip_id] = binomial
        if missing:
            raise RuntimeError(f"Missing tree tips: {missing[:10]}")
        pruned = prune_to_tips(tree, keep_ids)
        if pruned is None:
            raise RuntimeError("Pruned tree is empty")
        rename_tips(pruned, id_to_binomial)
        tips = collect_tips(pruned)
        if sorted(tips) != sorted(ordered["binomial_tree"].tolist()):
            raise RuntimeError("Tip set mismatch after pruning")
        # Align sample order to tip_order used in covariance: use ordered binomials
        cov = phylogenetic_covariance(pruned, ordered["binomial_tree"].tolist())
        return ordered, cov

    print("Fitting main OLS/PGLS on MCC tree...")
    results = {"sample_counts": sample_counts, "analyses": {}}

    subsets = [
        "main",
        "exclude_human",
        "exclude_chiroptera",
        "exclude_naked_mole_rat",
        "exclude_cetacea",
        "exclude_human_bats_nmr_cetacea",
        "felidae",
        "primates",
        "captivity_only",
        "quality_plus_questionable",
        "conversation_complete",
    ]
    responses = ["log10_adult_lifespan", "log10_max_longevity"]

    mcc_cov_cache = {}
    for subset_name in subsets:
        sample = subset_frame(flagged, subset_name)
        if len(sample) < 8:
            results["analyses"][subset_name] = {"n": int(len(sample)), "skipped": True}
            continue
        ordered, cov = covariance_for(sample, mcc_mapping, mcc_tree)
        mcc_cov_cache[subset_name] = (ordered, cov)
        block = {"n": int(len(ordered)), "skipped": False, "ols": {}, "pgls_mcc": {}}
        for y_col in responses:
            ols_fits = fit_models(ordered, y_col, None, "ols")
            pgls_fits = fit_models(ordered, y_col, cov, "pgls")
            block["ols"][y_col] = json_ready(ols_fits)
            block["pgls_mcc"][y_col] = json_ready(pgls_fits)
            if subset_name == "main" and y_col == "log10_adult_lifespan":
                resid = residual_table(ordered, pgls_fits["M4_gestation_maturity_mass"]["_fit"], y_col)
                resid.to_csv(OUT / "main_pgls_M4_residuals.csv", index=False)
                resid_m3 = residual_table(ordered, pgls_fits["M3_maturity_mass"]["_fit"], y_col)
                resid_m3.to_csv(OUT / "main_pgls_M3_residuals.csv", index=False)
        if subset_name == "main":
            block["predictor_correlations"] = (
                ordered[
                    [
                        "log10_gestation",
                        "log10_female_maturity_years",
                        "log10_adult_weight_g",
                        "log10_adult_lifespan",
                        "log10_max_longevity",
                        "log10_time_to_maturity_days",
                    ]
                ]
                .corr()
                .round(4)
                .to_dict()
            )
            block["vif_M4"] = vif_values(
                ordered,
                ["log10_gestation", "log10_female_maturity_years", "log10_adult_weight_g"],
            )
            # Pearson on raw logs, descriptive only
            block["pearson_log"] = {
                "gestation_vs_adult_lifespan": float(
                    ordered["log10_gestation"].corr(ordered["log10_adult_lifespan"])
                ),
                "maturity_vs_adult_lifespan": float(
                    ordered["log10_female_maturity_years"].corr(ordered["log10_adult_lifespan"])
                ),
                "mass_vs_adult_lifespan": float(
                    ordered["log10_adult_weight_g"].corr(ordered["log10_adult_lifespan"])
                ),
                "maturity_vs_mass": float(
                    ordered["log10_female_maturity_years"].corr(ordered["log10_adult_weight_g"])
                ),
                "gestation_vs_mass": float(
                    ordered["log10_gestation"].corr(ordered["log10_adult_weight_g"])
                ),
            }
        results["analyses"][subset_name] = block
        print(f"  finished subset {subset_name}: n={len(ordered)}")

    # Also OLS on main sample including species absent from the DNA-only tree
    ols_only = subset_frame(flagged, "main_ols_including_offtree")
    results["analyses"]["main_ols_including_offtree"] = {
        "n": int(len(ols_only)),
        "ols": {
            y_col: json_ready(fit_models(ols_only, y_col, None, "ols"))
            for y_col in responses
        },
    }

    print("Parsing 100-tree sample and repeating main PGLS...")
    sample_trees = read_nexus_trees(SAMPLE100_PATH)
    print(f"  loaded {len(sample_trees)} trees")
    main_sample = subset_frame(flagged, "main")
    multi = {
        y_col: {model: {"lambda": [], "aic": [], "maturity_coef": [], "gestation_coef": [], "mass_coef": []}
                for model in MODELS}
        for y_col in responses
    }
    for tree_i, (mapping, tree) in enumerate(sample_trees, start=1):
        local_index = index_tree_tips(mapping)
        ordered = main_sample.sort_values("binomial_tree").reset_index(drop=True)
        keep_ids = set()
        id_to_binomial = {}
        for binomial in ordered["binomial_tree"]:
            tip_id = local_index[binomial]
            keep_ids.add(tip_id)
            id_to_binomial[tip_id] = binomial
        pruned = prune_to_tips(tree, keep_ids)
        rename_tips(pruned, id_to_binomial)
        cov = phylogenetic_covariance(pruned, ordered["binomial_tree"].tolist())
        for y_col in responses:
            y = ordered[y_col].to_numpy(dtype=float)
            for model_name, predictors in MODELS.items():
                X = design_matrix(ordered, predictors)
                fit = pgls_fit(y, X, cov)
                names = ["intercept"] + predictors
                coef = {name: float(fit["beta"][i]) for i, name in enumerate(names)}
                multi[y_col][model_name]["lambda"].append(float(fit["lambda"]))
                multi[y_col][model_name]["aic"].append(float(fit["aic"]))
                multi[y_col][model_name]["maturity_coef"].append(
                    coef.get("log10_female_maturity_years", np.nan)
                )
                multi[y_col][model_name]["gestation_coef"].append(coef.get("log10_gestation", np.nan))
                multi[y_col][model_name]["mass_coef"].append(coef.get("log10_adult_weight_g", np.nan))
        if tree_i % 10 == 0:
            print(f"  trees completed: {tree_i}/100")

    multi_summary = {}
    for y_col, models in multi.items():
        multi_summary[y_col] = {}
        for model_name, series in models.items():
            multi_summary[y_col][model_name] = {
                key: summarize_multitree([v for v in vals if np.isfinite(v)])
                for key, vals in series.items()
                if any(np.isfinite(v) for v in vals)
            }
    results["pgls_100_trees_main"] = multi_summary

    # Boundary species residuals from main M3/M4
    resid_m4 = pd.read_csv(OUT / "main_pgls_M4_residuals.csv")
    boundary_names = [
        "Homo_sapiens",
        "Heterocephalus_glaber",
        "Cavia_porcellus",
        "Myotis_lucifugus",
        "Eptesicus_fuscus",
        "Balaena_mysticetus",
        "Tursiops_truncatus",
        "Phocoena_phocoena",
        "Felis_nigripes",
        "Panthera_tigris",
        "Panthera_leo",
        "Mus_musculus",
        "Loxodonta_africana",
    ]
    boundary = resid_m4[resid_m4["binomial_anage"].isin(boundary_names)].copy()
    # Felis catus is excluded from main sample; add a note row via conversation table later
    boundary.to_csv(OUT / "boundary_species_M4_residuals.csv", index=False)
    results["boundary_M4"] = boundary.to_dict(orient="records")
    results["main_M4_extreme_residuals"] = {
        "most_negative": resid_m4.nsmallest(10, "std_residual")[
            ["binomial_anage", "common_name", "order", "std_residual", "adult_lifespan_yrs"]
        ].to_dict(orient="records"),
        "most_positive": resid_m4.nlargest(10, "std_residual")[
            ["binomial_anage", "common_name", "order", "std_residual", "adult_lifespan_yrs"]
        ].to_dict(orient="records"),
        "abs_std_resid_gt_2_5": int((resid_m4["std_residual"].abs() > 2.5).sum()),
        "bats_mean_std_residual": float(
            resid_m4.loc[resid_m4["order"].eq("Chiroptera"), "std_residual"].mean()
        ),
        "bats_n": int((resid_m4["order"].eq("Chiroptera")).sum()),
        "cetacea_mean_std_residual": float(
            resid_m4.loc[resid_m4["order"].eq("Cetacea"), "std_residual"].mean()
        ),
        "felidae_mean_std_residual": float(
            resid_m4.loc[resid_m4["family"].eq("Felidae"), "std_residual"].mean()
        ),
    }

    # Felidae descriptive comparison, including cat from AnAge even though quality is questionable
    felidae = flagged[(flagged["family"].eq("Felidae")) & flagged["complete_macro_fields"]].copy()
    felidae.to_csv(OUT / "felidae_complete_fields.csv", index=False)
    if len(felidae) >= 5:
        results["felidae_descriptive"] = {
            "n_complete": int(len(felidae)),
            "mass_ratio_max_min": float(felidae["adult_weight_g"].max() / felidae["adult_weight_g"].min()),
            "longevity_ratio_max_min": float(
                felidae["maximum_longevity_yrs"].max() / felidae["maximum_longevity_yrs"].min()
            ),
            "gestation_ratio_max_min": float(felidae["gestation_days"].max() / felidae["gestation_days"].min()),
            "maturity_ratio_max_min": float(
                felidae["female_maturity_years"].max() / felidae["female_maturity_years"].min()
            ),
            "pearson_log_mass_vs_longevity": float(
                felidae["log10_adult_weight_g"].corr(felidae["log10_max_longevity"])
            ),
            "pearson_log_maturity_vs_longevity": float(
                felidae["log10_female_maturity_years"].corr(felidae["log10_max_longevity"])
            ),
            "pearson_log_gestation_vs_longevity": float(
                felidae["log10_gestation"].corr(felidae["log10_max_longevity"])
            ),
        }

    out_json = OUT / "macro_results.json"
    out_json.write_text(json.dumps(json_ready(results), indent=2, ensure_ascii=False), encoding="utf-8")
    print(f"Wrote {out_json}")


if __name__ == "__main__":
    main()
```
