## Supplement for "Gestation and Longevity: A developmental model for predicting maximum lifespan in mammals": replication.py

```
"""Transport old fits without retuning, test unit slope and tree variation."""
import numpy as np
import pandas as pd
import rebuild_macro_pgls as m

all_data=pd.read_csv(m.OUT/'external_species.csv')
old=pd.read_csv(m.OUT/'aging_species.csv').rename(columns={'Z':'y'})
wild=all_data.query("endpoint=='wild'").copy()
names=pd.read_csv(m.ROOT/'07_主分析样本.csv').set_index('binomial_anage').binomial_tree
assert not set(wild.binomial_anage)&set(old.binomial_anage)

def covariance(z,tree):
    mapping,node=tree
    index=m.index_tree_tips(mapping)
    labs=z.binomial_anage.map(names).tolist()
    tips={index[n]:n for n in labs}
    assert len(tips)==len(z)
    pruned=m.prune_to_tips(node,set(tips))
    m.rename_tips(pruned,tips)
    return m.phylogenetic_covariance(pruned,labs)

def estimate(z,V,spec):
    return m.pgls_fit(z.y.to_numpy(),m.design_matrix(z,list(spec)),V)

tree=m.read_nexus_trees(m.MCC_PATH)[0]
V=covariance(old,tree)
pred=wild[['binomial_anage','family','y']].copy()
for spec in ['M','MG','MA','MD','MAG','MDF']:
    fit=estimate(old,V,spec)
    if spec=='MD': assert abs(fit['beta'][-1]-.99216458)<1e-4
    pred[spec]=m.design_matrix(wild,list(spec))@fit['beta']
pred.to_csv(m.OUT/'transport_predictions.csv',index=False)
errors=pred.iloc[:,3:].sub(pred.y,axis=0)
print(pd.DataFrame({'mae':errors.abs().mean(),'family':errors.abs().groupby(pred.family).mean().mean(),'bias':errors.mean()}))
print('overlap',set(wild.binomial_anage)&set(all_data.query("endpoint=='mutation'").binomial_anage))
paired=all_data.query("endpoint=='wild_median' and binomial_anage in @wild.binomial_anage").copy()
assert len(paired)==len(wild)
for z in [wild,paired]:
    V=covariance(z,tree)
    for spec in ['MD','MAG']:
        fit=estimate(z,V,spec)
        print(z.endpoint.iloc[0],spec,fit['beta'],fit['se'])
    fixed=z.copy()
    fixed.y-=fixed.D
    print('AIC fixed minus free',estimate(fixed,V,'M')['aic']-estimate(z,V,'MD')['aic'])
rng=np.random.default_rng(4271)
groups=[np.array(v) for v in wild.groupby('family').indices.values()]
ix=[np.concatenate([groups[i] for i in rng.integers(0,len(groups),len(groups))]) for _ in range(5000)]
X=m.design_matrix(wild,['M','D'])
y=wild.y.to_numpy()
b=np.array([np.linalg.lstsq(X[i],y[i],rcond=None)[0][-1] for i in ix])
print('family bootstrap OLS',np.quantile(b,[.025,.975]))
np.savetxt(m.OUT/'wild_family_bootstrap.csv',b,header='D',comments='')
results=[]
for i,tree in enumerate(m.read_nexus_trees(m.SAMPLE100_PATH)):
    for label in ['wild','mutation','protein']:
        z=all_data[all_data.endpoint==label]
        v=covariance(z,tree)
        fit=estimate(z,v,'MD')
        results.append([i+1,label,fit['beta'][-1],fit['lambda'],estimate(z,v,'MAG')['beta'][-1]])
out=pd.DataFrame(results,columns='tree endpoint slope lambda gestation_given_maturity'.split())
assert len(out)==300
out.to_csv(m.OUT/'external_trees.csv',index=False)
print(out.groupby('endpoint').agg({'slope':['min','max'],'gestation_given_maturity':['min','max']}))
```
