## Supplement for "Gestation and Longevity: A developmental model for predicting maximum lifespan in mammals": timeline_figure.py

```
#!/usr/bin/env python3
"""Developmental timeline from conception to female sexual maturity."""

from pathlib import Path

import matplotlib

matplotlib.use("Agg")
from matplotlib import pyplot as plt
from matplotlib.font_manager import FontProperties

from zh_font import zh_font

ROOT = Path(__file__).resolve().parents[1]
ZH_FONT = zh_font(10)
NAVY, TEAL, RUST, GOLD, GREEN = "#18354b", "#1f4e79", "#c46b3a", "#d4a017", "#3d8b7a"

# Days from conception. Missing nodes stay missing.
SPECIES = {
    "zh": [
        ("豚鼠", 68, None, None, 134),
        ("裸鼹鼠", 70, 99, None, 298),
        ("虎", 105, 114.03, 226.0, 1373),
    ],
    "en": [
        ("Guinea pig", 68, None, None, 134),
        ("Naked mole-rat", 70, 99, None, 298),
        ("Tiger", 105, 114.03, 226.0, 1373),
    ],
}

LABELS = {
    "zh": {
        "nodes": ["受精", "器官形成", "出生", "睁眼", "断奶", "性成熟"],
        "prenatal": "出生前",
        "postnatal": "出生后至性成熟",
        "title_a": "A    从受精到性成熟",
        "title_b": "B    三个物种的时间分配",
        "title_c": "C    三个物种的绝对发育时间",
        "xlabel": "占受精至性成熟总时长的比例（%）",
        "xlabel_c": "从受精到性成熟的天数",
        "pre_label": "出生前",
        "post_label": "出生后至性成熟",
        "legend": ["受精至出生", "出生至睁眼", "睁眼至断奶", "其后至性成熟"],
        "days": "{n} 天",
        "missing": "，部分节点未记录",
        "file": "timeline_zh.png",
    },
    "en": {
        "nodes": ["Conception", "Organogenesis", "Birth", "Eye opening", "Weaning", "Maturity"],
        "prenatal": "Before birth",
        "postnatal": "Birth to maturity",
        "title_a": "A    From conception to sexual maturity",
        "title_b": "B    Time allocation in three species",
        "title_c": "C    Absolute developmental time in three species",
        "xlabel": "Share of the interval from conception to maturity (%)",
        "xlabel_c": "Days from conception to maturity",
        "pre_label": "Before birth",
        "post_label": "Birth to maturity",
        "legend": ["Conception to birth", "Birth to eye opening", "Eye opening to weaning", "Then to maturity"],
        "days": "{n} days",
        "missing": "; some nodes unrecorded",
        "file": "timeline_en.png",
    },
}


def draw(lang):
    labels = LABELS[lang]
    font = ZH_FONT if lang == "zh" else FontProperties(size=10)
    fig, (ax0, ax1, ax2) = plt.subplots(
        3, 1, figsize=(9.2, 8.4), gridspec_kw={"height_ratios": [0.95, 1.35, 1.35]}, layout="constrained"
    )

    nodes = list(zip([0.04, 0.22, 0.40, 0.56, 0.72, 0.92], labels["nodes"]))
    ax0.set_xlim(0, 1)
    ax0.set_ylim(0, 1)
    ax0.axis("off")
    ax0.plot([0.04, 0.92], [0.55, 0.55], color=NAVY, lw=2.2, solid_capstyle="round")
    ax0.annotate(
        "",
        xy=(0.40, 0.55),
        xytext=(0.04, 0.55),
        arrowprops=dict(arrowstyle="-", color=TEAL, lw=6, shrinkA=0, shrinkB=0),
    )
    for x, name in nodes:
        ax0.plot(x, 0.55, "o", color=NAVY, ms=7, zorder=3)
        ax0.text(x, 0.78, name, ha="center", va="bottom", fontproperties=font, color=NAVY)
    ax0.text(0.22, 0.28, labels["prenatal"], ha="center", fontproperties=font, color=TEAL)
    ax0.text(0.66, 0.28, labels["postnatal"], ha="center", fontproperties=font, color=GREEN)
    ax0.set_title(labels["title_a"], loc="left", fontproperties=font, color=NAVY)

    ax1.set_xlim(0, 100)
    ax1.set_ylim(-0.6, 2.7)
    for i, (name, birth, eye, wean, total) in enumerate(SPECIES[lang]):
        y = 2 - i
        ax1.barh(y, 100, height=0.28, color="#e6eceb", zorder=1)
        colors = [TEAL, RUST, GOLD, GREEN]
        xs = [birth, eye, wean, total]
        start = 0
        for x, col in zip(xs, colors):
            if x is None:
                continue
            ax1.barh(y, 100 * (x - start) / total, left=100 * start / total, height=0.28, color=col, zorder=2)
            start = x
        ax1.text(-1.5, y, name, ha="right", va="center", fontproperties=font, color=NAVY)
        note = labels["days"].format(n=int(total))
        if eye is None or wean is None:
            note += labels["missing"]
        ax1.text(101.5, y, note, ha="left", va="center", fontproperties=font, color="#445567", fontsize=8)
    ax1.set_yticks([])
    ax1.set_xlabel(labels["xlabel"], fontproperties=font)
    handles = [
        plt.Rectangle((0, 0), 1, 1, color=TEAL, label=labels["legend"][0]),
        plt.Rectangle((0, 0), 1, 1, color=RUST, label=labels["legend"][1]),
        plt.Rectangle((0, 0), 1, 1, color=GOLD, label=labels["legend"][2]),
        plt.Rectangle((0, 0), 1, 1, color=GREEN, label=labels["legend"][3]),
    ]
    ax1.legend(handles=handles, ncol=4, frameon=False, prop=font, loc="upper center", bbox_to_anchor=(0.5, -0.22))
    ax1.set_title(labels["title_b"], loc="left", fontproperties=font, color=NAVY)
    ax1.spines[["right", "top", "left"]].set_visible(False)

    ax2.set_xlim(0, 1500)
    ax2.set_ylim(-0.6, 2.7)
    for i, (name, birth, _eye, _wean, total) in enumerate(SPECIES[lang]):
        y = 2 - i
        post = total - birth
        ax2.barh(y, birth, height=0.34, color=TEAL, zorder=2)
        ax2.barh(y, post, left=birth, height=0.34, color=GREEN, zorder=2)
        ax2.text(-20, y, name, ha="right", va="center", fontproperties=font, color=NAVY)
        ax2.text(total + 18, y, labels["days"].format(n=int(total)), ha="left", va="center", fontproperties=font, color="#445567", fontsize=8)
    ax2.set_yticks([])
    ax2.set_xlabel(labels["xlabel_c"], fontproperties=font)
    ax2.legend(
        handles=[
            plt.Rectangle((0, 0), 1, 1, color=TEAL, label=labels["pre_label"]),
            plt.Rectangle((0, 0), 1, 1, color=GREEN, label=labels["post_label"]),
        ],
        ncol=2,
        frameon=False,
        prop=font,
        loc="upper center",
        bbox_to_anchor=(0.5, -0.28),
    )
    ax2.set_title(labels["title_c"], loc="left", fontproperties=font, color=NAVY)
    ax2.spines[["right", "top", "left"]].set_visible(False)
    fig.savefig(ROOT / "analysis/figures" / labels["file"], dpi=210, bbox_inches="tight", pad_inches=0.18)
    plt.close(fig)


def main():
    draw("zh")
    draw("en")


if __name__ == "__main__":
    main()
```
