## Supplement for "Gestation and Longevity: A developmental model for predicting maximum lifespan in mammals": zh_font.py

```
"""Locate a Chinese font on macOS, Linux or Windows."""
from pathlib import Path

from matplotlib.font_manager import FontProperties

CANDIDATES = [
    "/System/Library/Fonts/STHeiti Light.ttc",
    "/System/Library/Fonts/PingFang.ttc",
    "/System/Library/Fonts/Supplemental/Songti.ttc",
    "/Library/Fonts/Arial Unicode.ttf",
    "/usr/share/fonts/opentype/noto/NotoSansCJK-Regular.ttc",
    "/usr/share/fonts/noto-cjk/NotoSansCJK-Regular.ttc",
    "/usr/share/fonts/truetype/noto/NotoSansCJK-Regular.ttc",
    "/usr/share/fonts/truetype/wqy/wqy-microhei.ttc",
    "/usr/share/fonts/truetype/arphic/uming.ttc",
    "C:/Windows/Fonts/msyh.ttc",
    "C:/Windows/Fonts/simhei.ttf",
    "C:/Windows/Fonts/simsun.ttc",
]


def zh_font(size=10):
    for path in CANDIDATES:
        if Path(path).exists():
            return FontProperties(fname=path, size=size)
    return FontProperties(size=size)
```
