## Supplement for "Gestation and Longevity: A developmental model for predicting maximum lifespan in mammals": SOURCE.md

# Data sources for the rebuilt macro comparison

Download date: 2026-12-21.

## AnAge

- File: `anage_dataset_build15.zip` → `anage_data.txt`
- URL: https://genomics.senescence.info/species/dataset.zip
- Stable build: AnAge Build 15, released 2023-07-03
- Release notes: https://genomics.senescence.info/species/release.html
- Citation: de Magalhães, J. P. & Costa, J. (2009). A database of vertebrate longevity records and their relation to other life-history traits. *Journal of Evolutionary Biology* 22:1770–1774. HAGR citation also requested by the database: Tacutu et al. (2013) *Nucleic Acids Research* 41:D1027–D1033.
- Note from HAGR: the downloadable file is the latest **stable build** and may differ slightly from the live website after later corrections. This analysis uses the frozen Build 15 dump so the table can be rebuilt from a single file. A live-page spot check of *Felis catus* on 2026-12-21 matched the dump (maximum longevity 30 years, gestation 65 days, female maturity 289 days, adult weight 3,900 g, data quality Questionable).

## Phylogeny

- Source: Upham, Esselstyn & Jetz (2019). Inferring the mammal tree. *PLOS Biology* 17:e3000494.
- Trees used: DNA-only, node-dated exponential backbone.
- Maximum clade credibility tree: `MamPhy_DNAonly_NDexp_MCC.tre`
- 100-tree sample: `MamPhy_DNAonly_NDexp_sample100.trees`
- Download: GitHub `n8upham/MamPhy_v1/_DATA/`
  - `MamPhy_fullPosterior_BDvr_DNAonly_4098sp_topoFree_NDexp_MCC_v2_target.tre`
  - `MamPhy_fullPosterior_BDvr_DNAonly_4098sp_topoFree_NDexp_v2_sample100_nexus.trees`
- These are the DNA-only trees recommended for single-tree work (MCC) and for propagating topological uncertainty (sample of trees). Completed trees with imputed missing species were not used.


## Additional External Datasets (Stages 15–19)

- **PanTHERIA**: `PanTHERIA_1-0_WR05_Aug2008.txt` — Jones et al. (2009) *Ecology* 90:2648 (species-level developmental milestones including eye opening, weaning, dispersal, and age at first birth).
- **Wild Mammalian Demography (Siler Mortality Parameters)**: `pnas.1911999117.sd03.xlsx` — Supplementary Dataset S03 from Lemaître et al. (2020) *PNAS* 117(15):8546–8553 (134 populations across 101 wild mammal species; adult mortality baseline $b_0$, aging rate $b_1$, and median adult lifespan).
- **Mammalian Somatic Mutation Rates**: `m4.xlsx`, `m7.xlsx`, `m9.xlsx` — Supplementary tables from Cagan et al. (2022) *Nature* 604:517–524 (whole-genome somatic substitution and indel rates per year in colonic crypts across mammalian species).
- **Mammalian Proteome Turnover Kinetics**: `p5.xlsx` — Supplementary dataset from Swovick et al. (2021) *Molecular & Cellular Proteomics* 20:100041 (pSILAC protein degradation rate constants $k_{\mathrm{deg}}$ in primary fibroblasts across 12 mammalian species).
- **In Vitro Segmentation Clock & Embryonic Tempo**: `hes7.csv`, `tempo_measurements.csv` — Compiled from Lázaro et al. (2023) *Cell Stem Cell* 30:938–949, Matsuda et al. (2020) *Science* 369:1450–1455, and Rayon et al. (2020) *Science* 369:eaba7667.
