## Supplement for "Gestation and Longevity: A developmental model for predicting maximum lifespan in mammals": README.md

# Gestation and lifespan | Supplementary material

Zilong Wu and Senyan Zhang, Orion Biotech, New Zealand; Sanjita (Beijing) Biotechnology Co., Ltd. (三极塔（北京）生物科技), Beijing, China

This archive contains the frozen analysis inputs, checksums, scripts and derived tables needed to rebuild the manuscript results. Third-party files are redistributed only as the frozen copies used in the analysis; cite the original sources in data/SOURCE.md. Use AnAge Build 15, not a later release.

## Dependencies

The rebuild was checked with Python 3.12 and these package versions:

- numpy==2.5.5
- pandas==3.1.2
- scipy==1.18.1
- matplotlib==3.11.2
- openpyxl==3.1.5

Chinese figure lettering searches common font paths on macOS, Linux and Windows. If no Chinese font is found, the English figures can still be regenerated.

## Run in a fresh copy

```sh
python -m pip install numpy==2.5.5 pandas==3.1.2 scipy==1.18.1 matplotlib==3.11.2 openpyxl==3.1.5
python analysis/rebuild_from_data.py
```

The script writes `07_主分析样本.csv`, `analysis/output/` and `analysis/figures/`. Regeneration overwrites derived tables.

## Reading the outputs

- Figure 1 and Figure 2 use gestation_figure.py and 07_主分析样本.csv. Figure 3 uses timeline_figure.py; panel B shows time allocation and panel C shows absolute developmental time. Figure 4 uses paired_endpoints.py and paired_fits.csv. Figure 5 reads development_orders.csv. Figure 6 reads external_fits.csv and plots the M+D slopes of H, mutation rate and protein degradation on D.
- Table 1 reports leave-one-order-out predictions for the guinea pig and naked mole-rat from development_predictions.csv, outcome T, models M, MG and MDF, with Rodentia held out.
- Table 2 is the segmentation-clock compilation in data/hes7.csv and data/tempo_measurements.csv.
- Table 3 uses growth_cv (B, W), eye_cv, development_orders and external_mae (wild). Average errors equally across held-out groups.
- M, G, A, D, F denote adult mass, gestation, postnatal female maturity, total duration and prenatal fraction. Continuous predictors are on log10 scales. For the macro models T is total maximum longevity, Y is maximum longevity minus postnatal age at maturity in years.
- The conservative mutation and protein panels correspond to mutation and protein in external_fits.csv. The 0.984 slope of H on D is the M+D estimate. The M+D+F slope is 0.972.
