## Supplementary figures and images for "Gestation and Longevity: A developmental model for predicting maximum lifespan in mammals"

### figure1.png

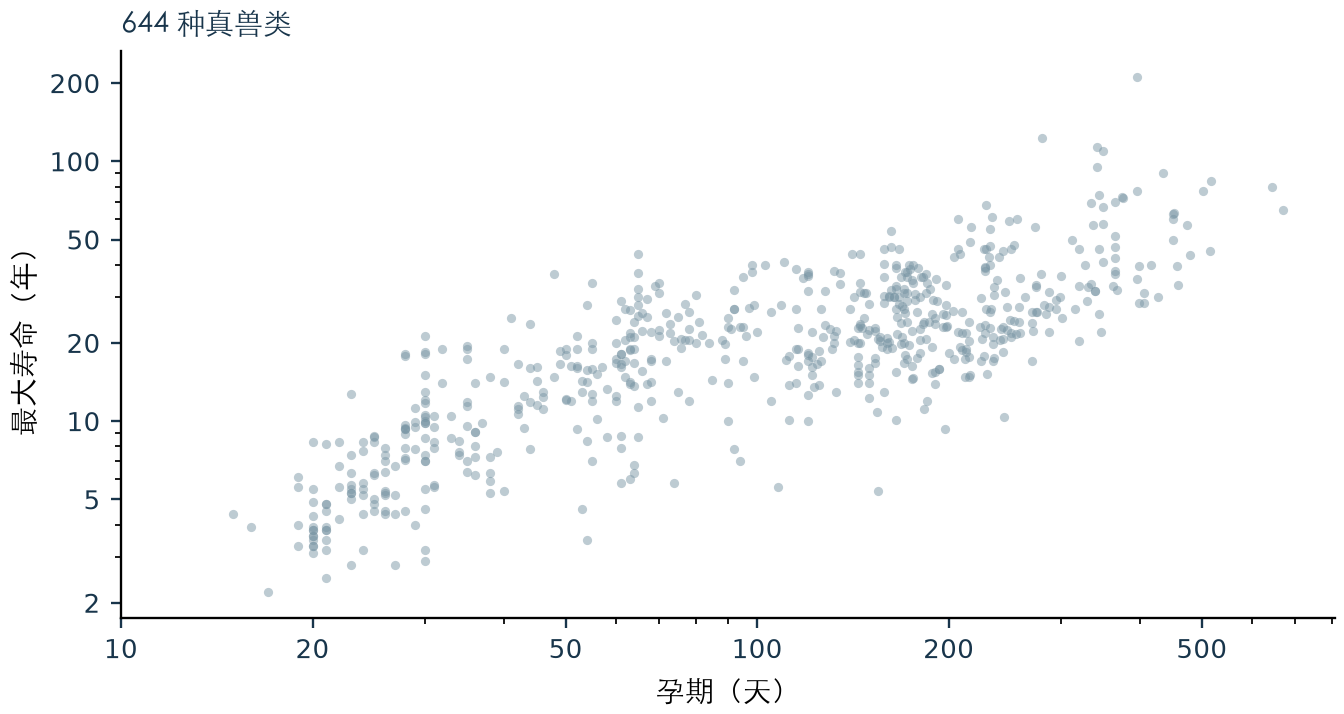

### figure1.png

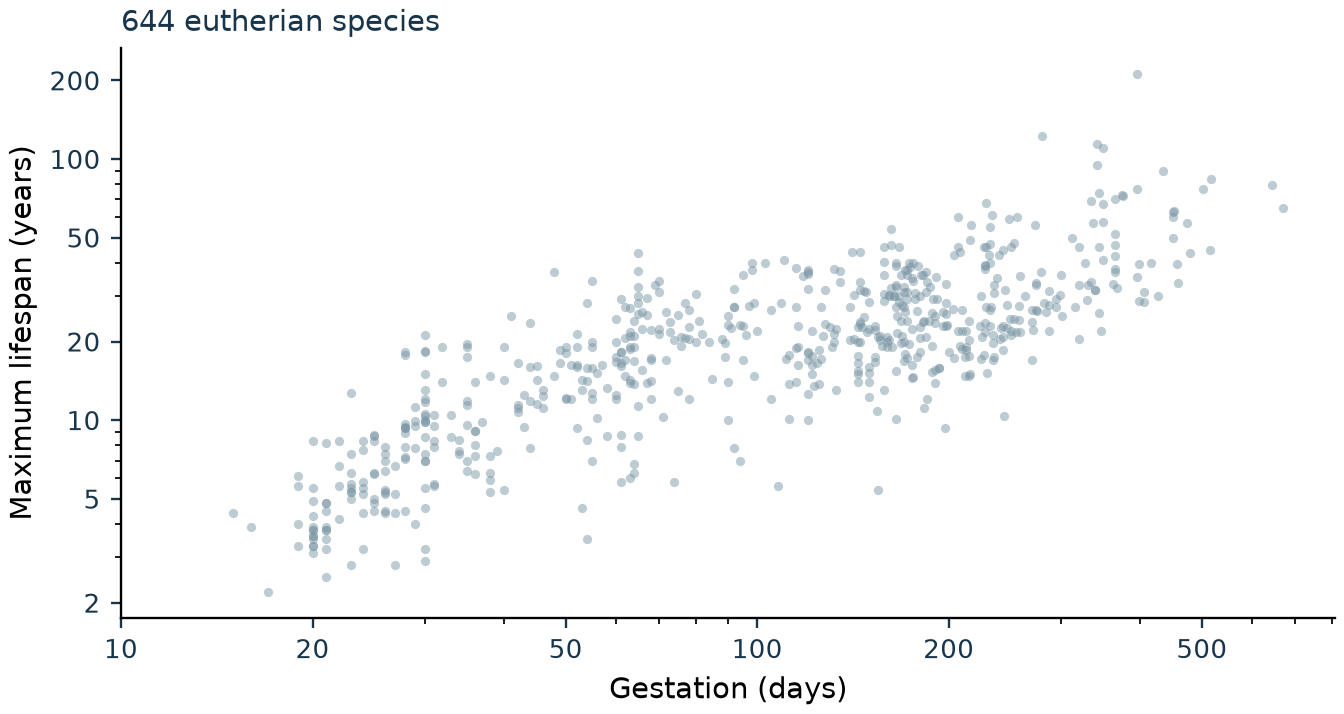

### figure2.png

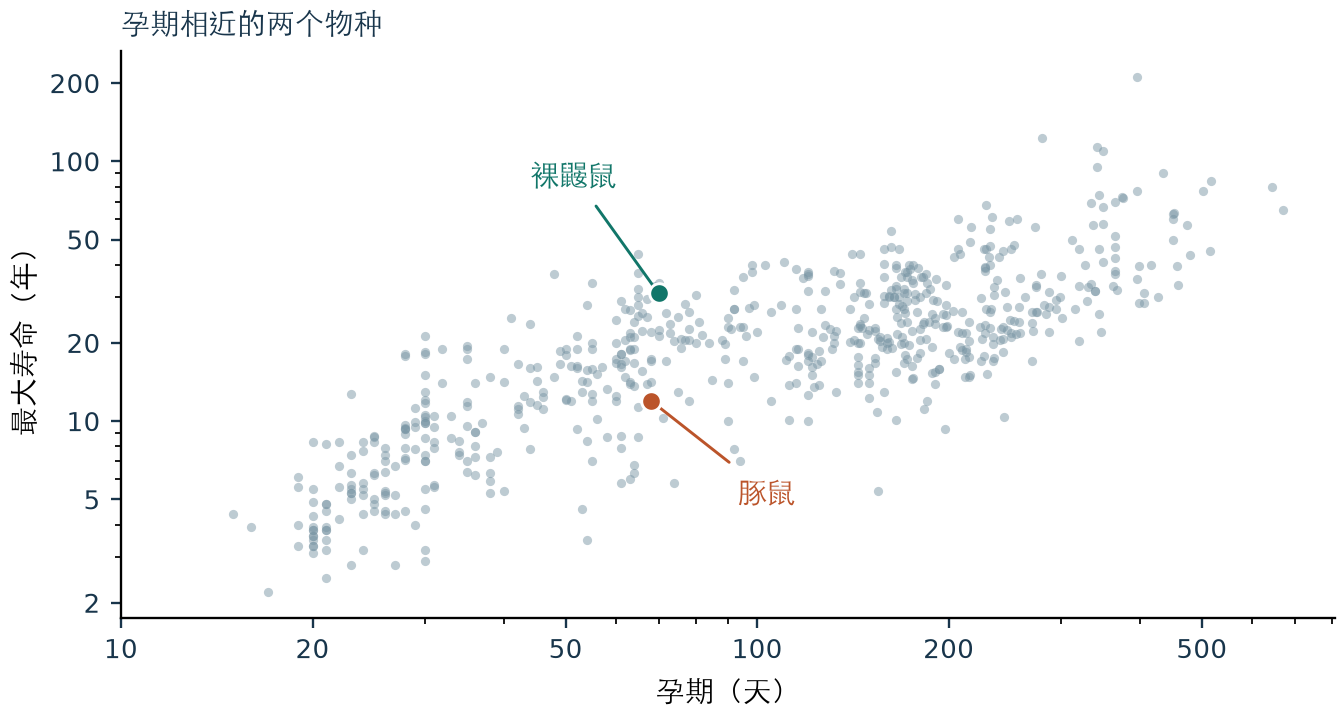

### figure2.png

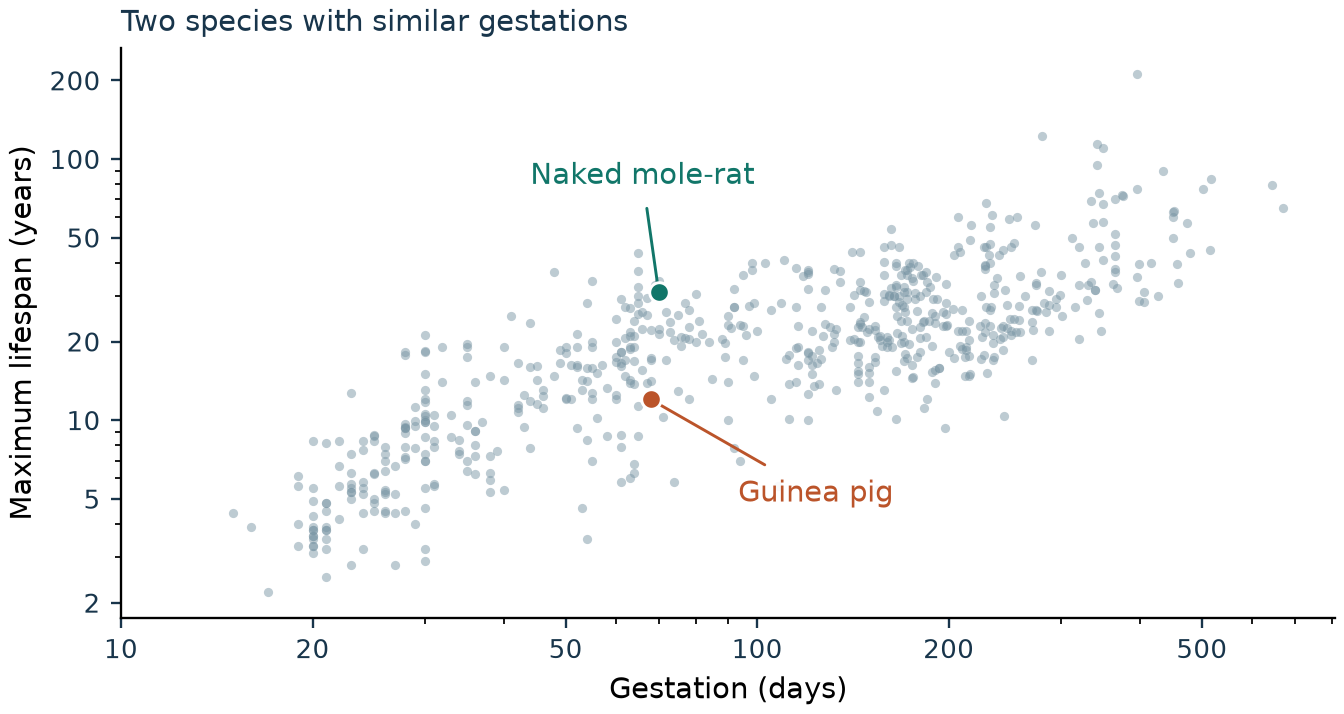

### figure3.png

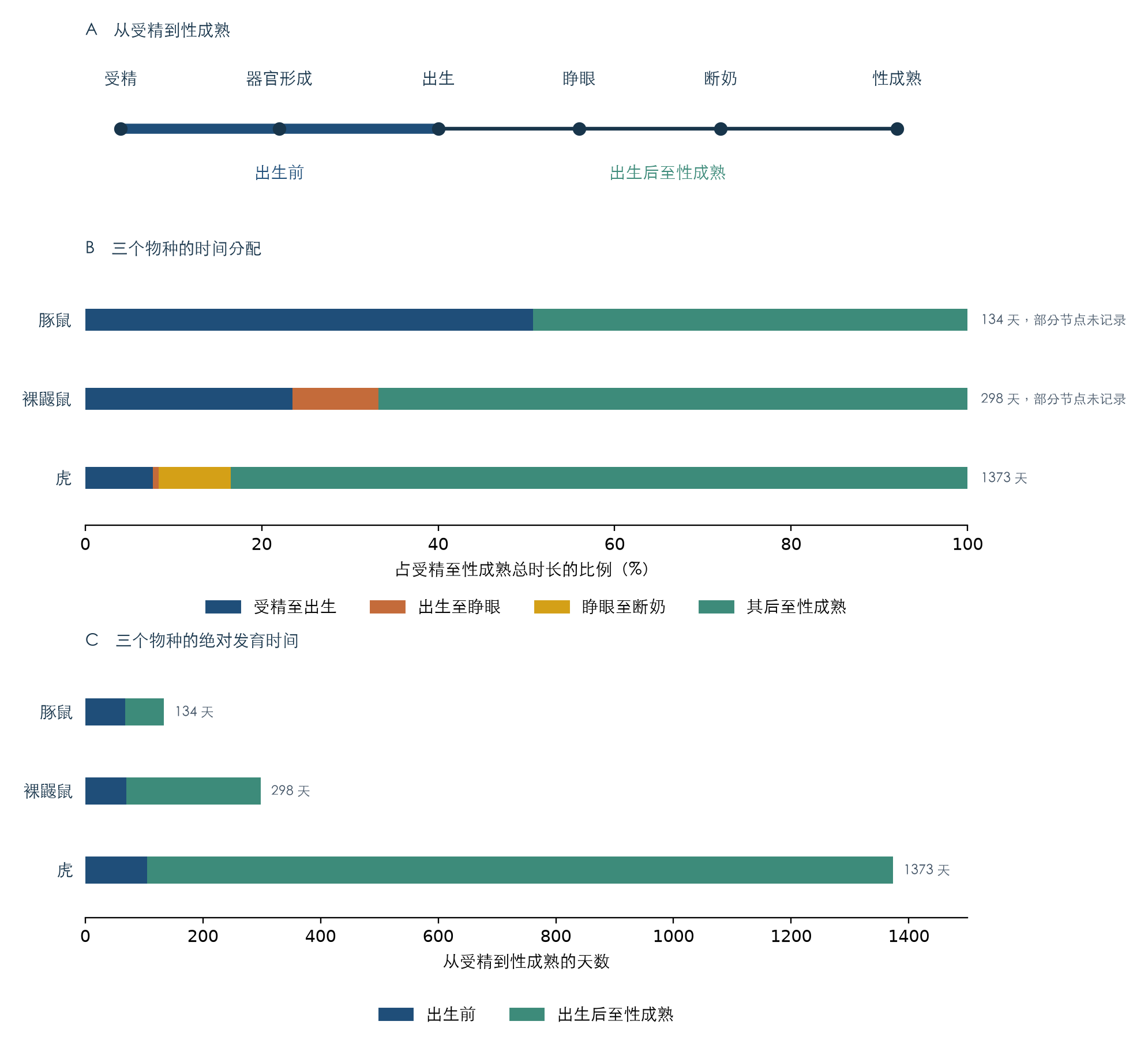

### figure3.png

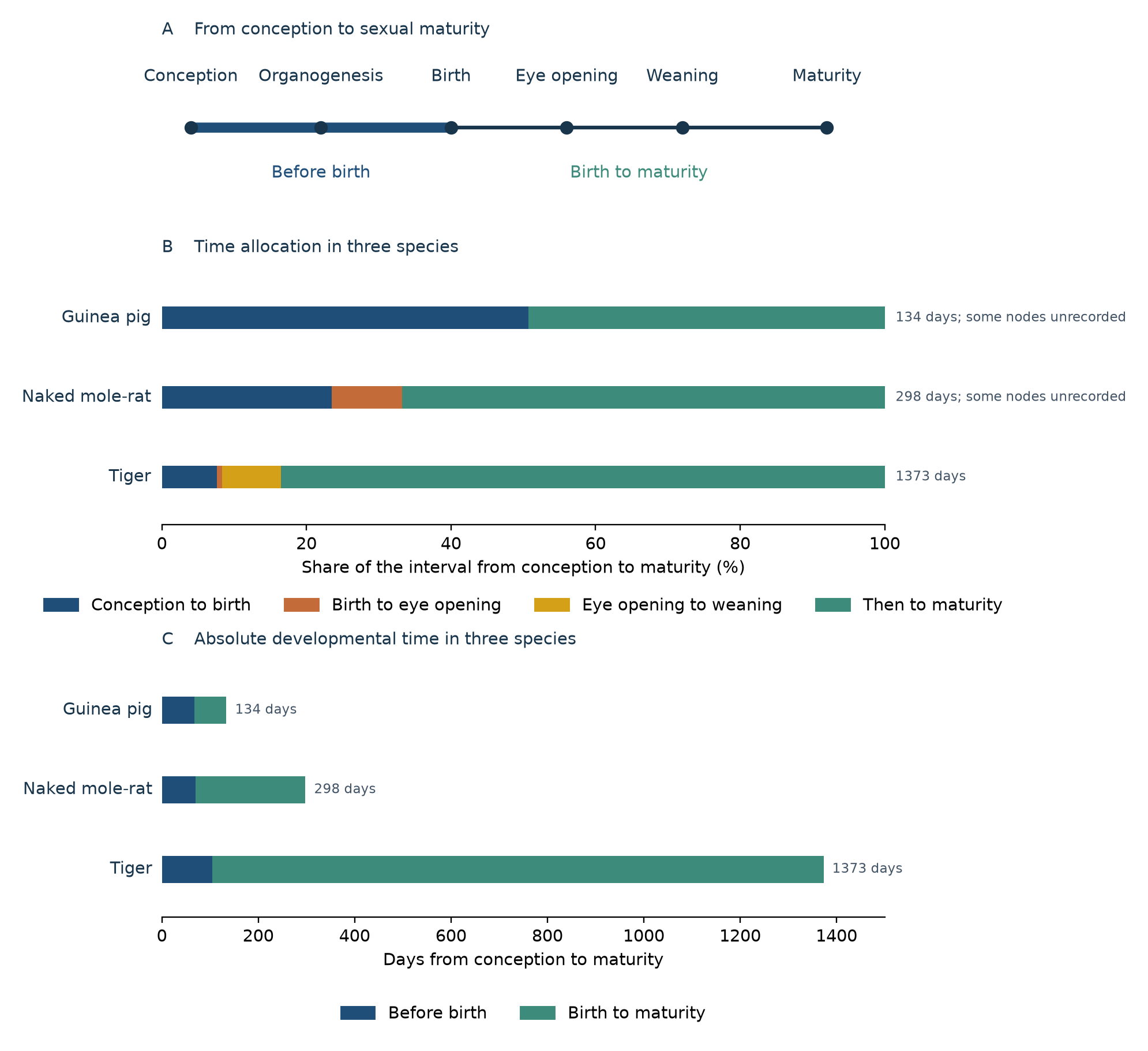

### figure4.png

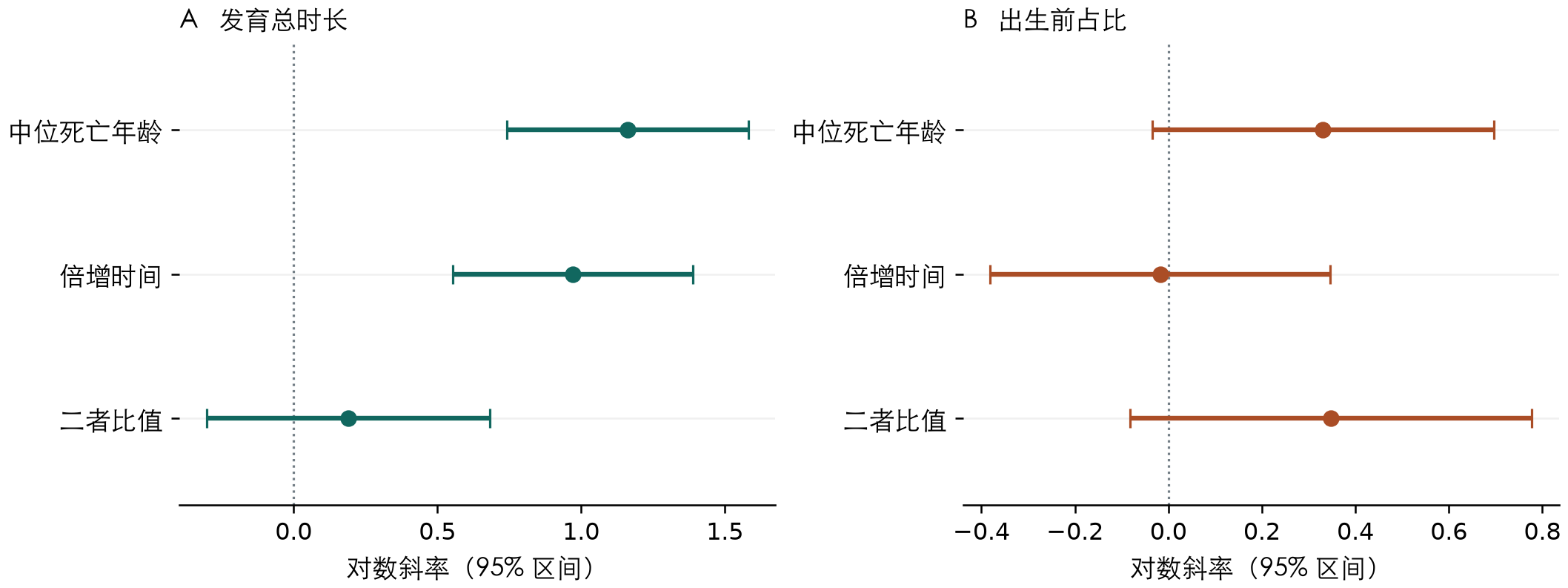

### figure4.png

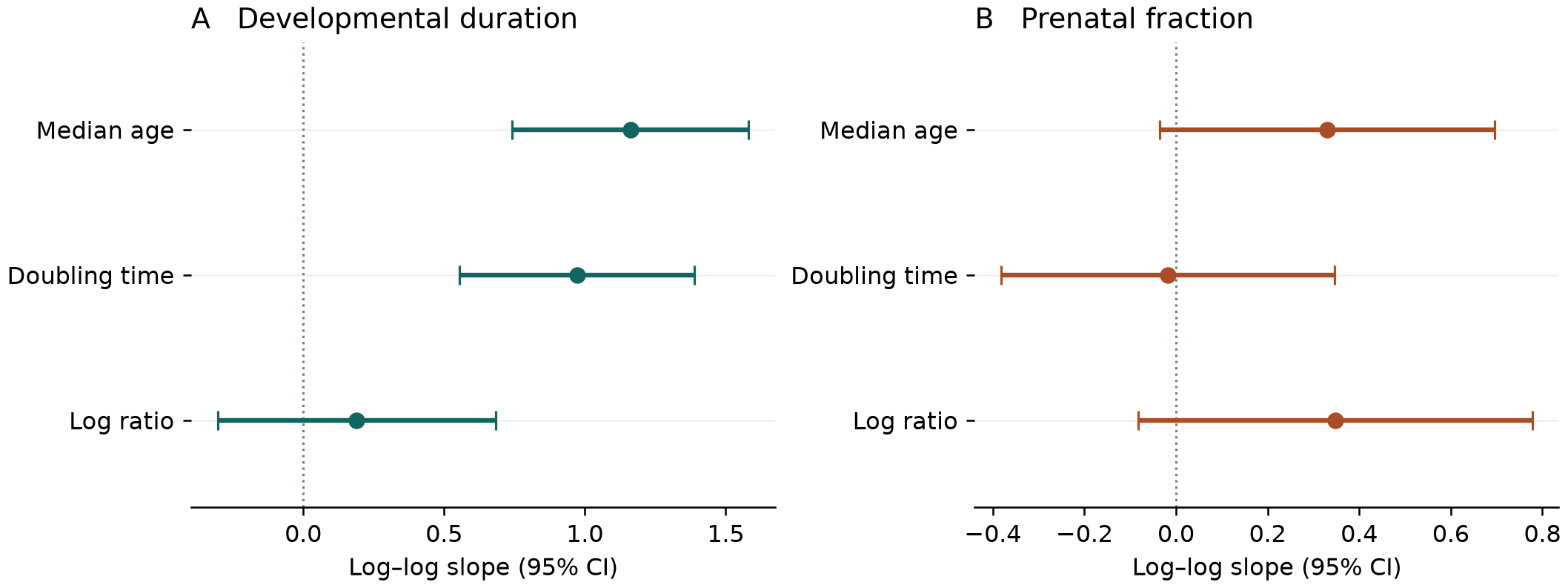

### figure5_en.png

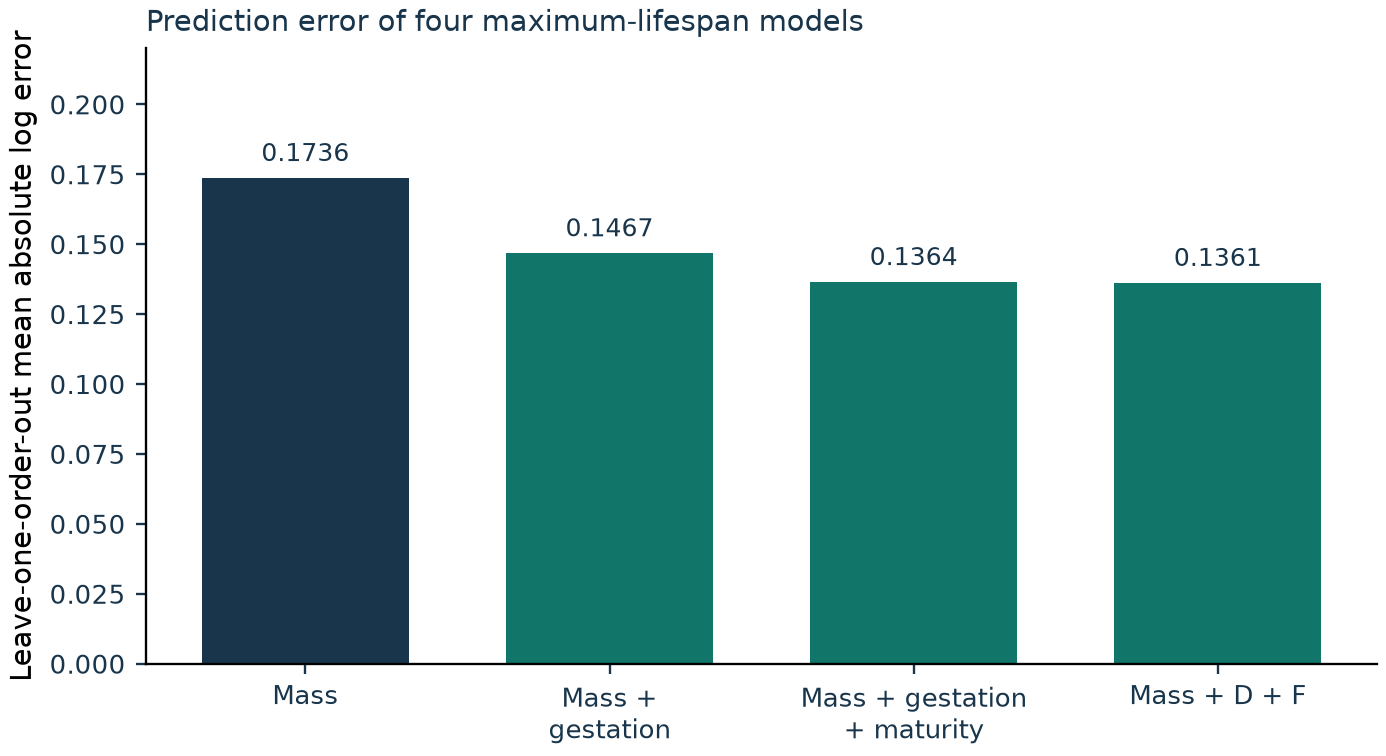

### figure5_zh.png

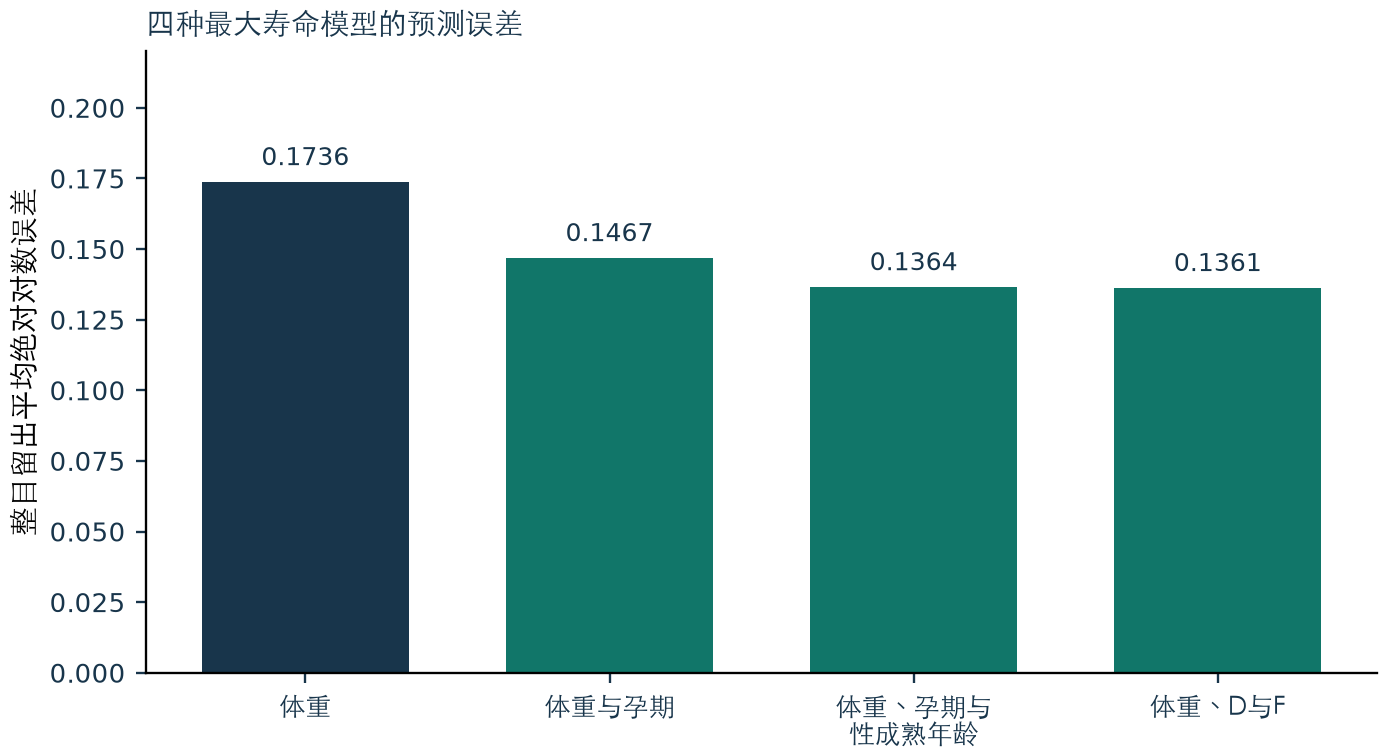

### figure6_en.png

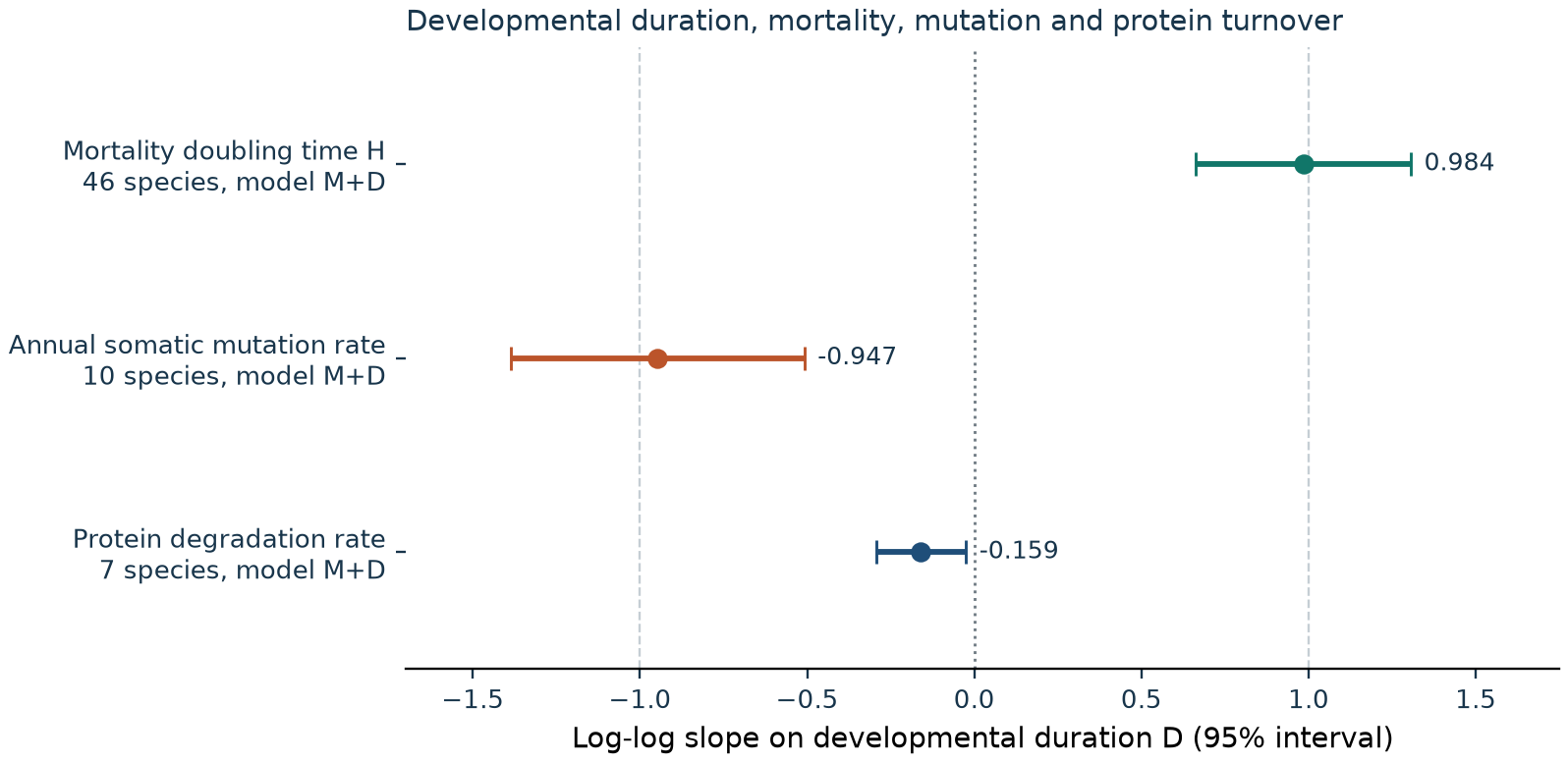

### figure6_zh.png

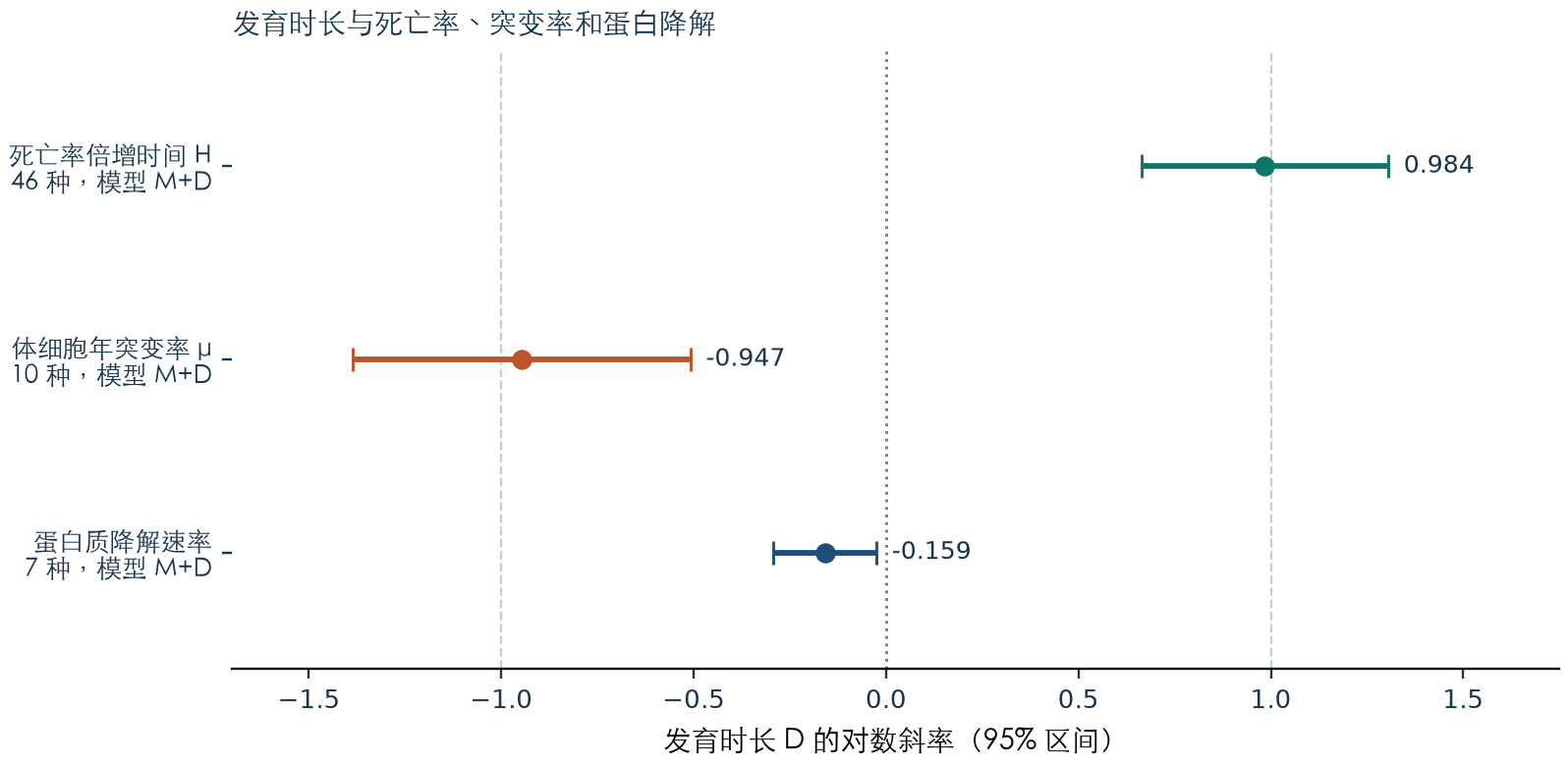
